# Cerebrovascular transport of monoamine tracers and regulation of droxidopa-evoked noradrenaline signalling by endothelial dopa decarboxylase

**DOI:** 10.64898/2026.12.10.773026

**Authors:** Nils Korte, Emily Knorr, Max Curtis, Remi Hirsh, Ryan Guardado, Elizabeth D. Buttermore, Huma Sethi, David Attwell, Beth Stevens

## Abstract

Capillaries, which are formed by endothelial cells and pericytes, make up most of the brain’s vasculature and their transport and metabolism of neurotransmitters may regulate neuronal function and behaviour. Using live brain slices from mice and humans, we screen various monoamine-like analogues and find that FFN270 - a substrate of the norepinephrine transporter - labels over 89% of cortical capillary pericytes and endothelial cells. In mice, FFN270 uptake is strongest in capillaries and largely absent in arterioles, other non-neuronal cells or peripheral vessels. Endothelial-mediated conversion of droxidopa to noradrenaline via dopa decarboxylase raises cortical noradrenaline levels sensed by neurons in vivo. In endothelial dopa decarboxylase knockout mice, spontaneous movement increases after droxidopa treatment in the presence of a peripheral dopa decarboxylase inhibitor. Thus, endothelial dopa decarboxylase contributes to droxidopa-evoked noradrenaline signalling and locomotor responses. These findings highlight the microvasculature as a potential target for catecholamine precursor therapies.

## Introduction

The blood-brain barrier (BBB) is comprised of endothelial cells (ECs), pericytes, smooth muscle cells (SMCs), and astrocytes (Fig. 1a-b). Together these cells form a specialised border between the blood and the mostly non-proliferating glia and neurons of the central nervous system (CNS). The BBB not only prevents the entry of toxic blood-borne molecules into the brain, it also has important roles in removing waste metabolites and supplying neurons with essential solutes such as glucose to generate energy, all of which supports normal cognitive function.

**Fig. 1:**
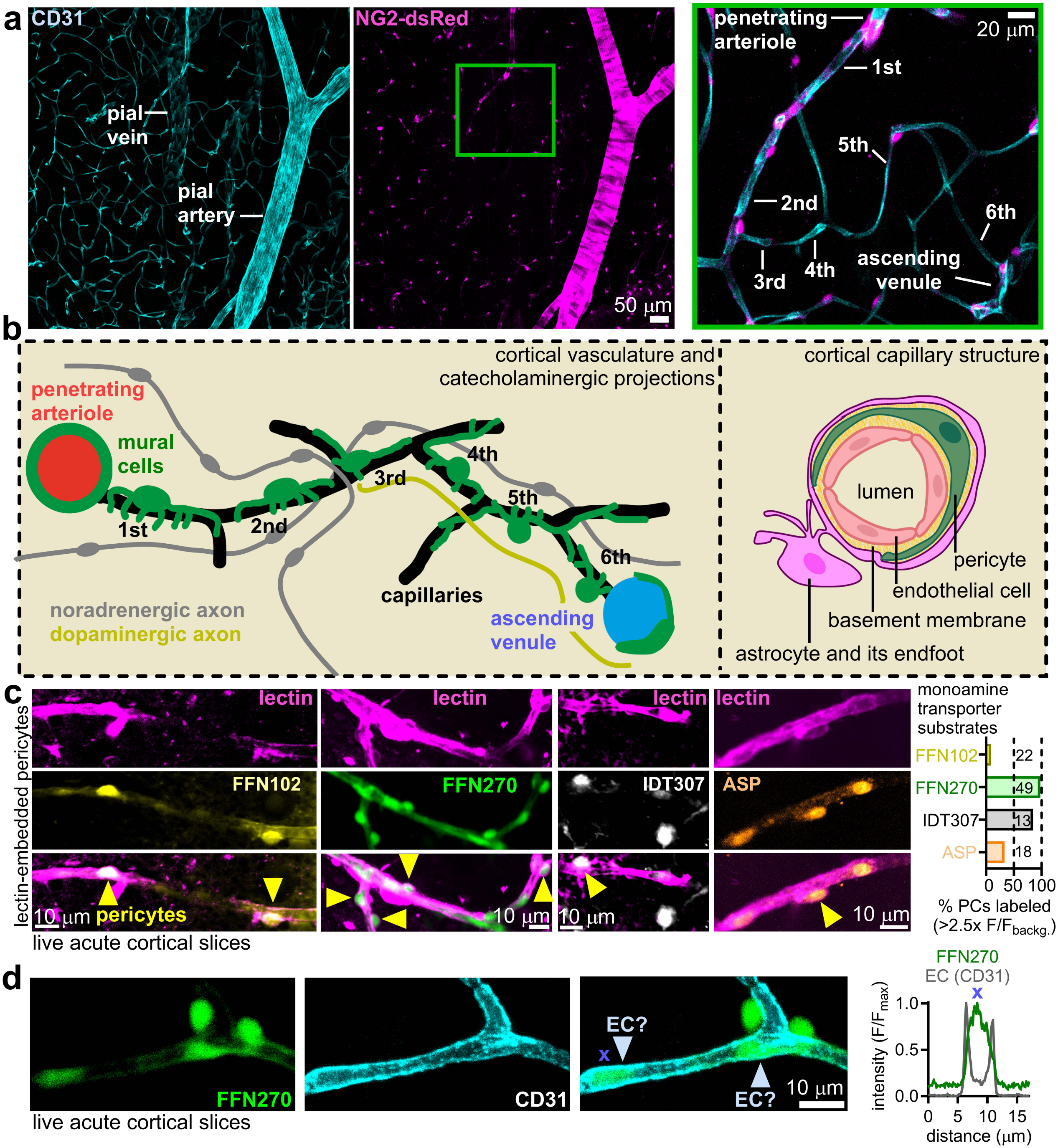
Fluorescent analogues of monoamine transporters label capillary pericytes in acute cortical brain slices. **a** Overview of the vasculature with endothelial cells (ECs) labelled using CD31 and mural cells (pericytes and smooth muscle cells) labelled using dsRed in the cerebral cortex of a NG2-DsRed mouse. Green box shows zoom-in of a penetrating arteriole (PA), capillaries and an ascending venule (AV). Capillary branch orders from the PA are indicated where the 1^st^ order refers to the 1^st^ branch from the PA, the 2^nd^ order to the 2^nd^ branch etc. **b** Schematic of vasculature with dense noradrenergic axons and more sparse dopaminergic axons in cerebral cortex^34^. Right: cross-section of capillary – endothelial cells are surrounded by pericytes and astrocyte endfeet. Pericytes are embedded in the basement membrane. **c** Confocal imaging of pericytes labelled using lectin in live acute cortical slices incubated with fluorescent monoamine transporter substrates including IDT307, ASP and false fluorescent neurotransmitters (FFN102, FFN270). From 4-5 mice per substrate condition aged P21-P83 (3 males, 2 females). **d** FFN270 labels cells outlined by the cell membrane endothelial cell (EC) marker CD31 (arrow). The blue cross in the right image indicates where the CD31 or FFN270 fluorescent intensity line profiles were drawn by placing a line across the capillary and measuring its fluorescence intensity profile (quantified in the right graph where fluorescence (F) values from the line profile were normalised to the maximum fluorescence (F_max_) value measured across the line). Source data are provided as a Source Data file.

Unlike ECs of the periphery, BBB ECs have a very low rate of endocytotic vesicle-mediated transcytosis and they have specialised tight junctions limiting paracellular diffusion of molecules, with most large molecules being selectively trafficked across the BBB via a wide array of endothelial transporters^1,2^. Some of these transporters, like the glucose transporter GLUT1, are well characterised^3^. However, the identities of other transporters, including influx and efflux transporters for the catecholamines dopamine (DA) and noradrenaline (NA) and their precursors L-3,4-dihydroxyphenylalanine (levodopa) and L-threo-3,4-dihydroxyphenylserine (droxidopa), remain incompletely understood, even though there is a clinical need to restore these neurotransmitters to their normal levels in a wide range of neurological diseases.

DA and NA levels can be restored in the extracellular space of the brain by manipulating their breakdown or synthesis, administering their precursors, or by blocking their neuronal re-uptake via DA or NA transporters (DAT and NET, respectively). For example, in Parkinson’s disease (PD), the loss of dopaminergic neurons leads to motor symptoms that can be managed with the DA precursor levodopa^4–7^, which unlike DA crosses the BBB after which it is converted to DA via dopa decarboxylase (DDC). Furthermore, strategies aimed at normalising levels of cerebral NA, which is released from locus coeruleus (LC) axons projecting widely throughout the brain, are being tested in PD, Rett syndrome, depression, attention-deficit/hyperactivity disorder (ADHD), post-traumatic stress disorder and Alzheimer’s disease, where dysfunction of LC neurons may interfere with the noradrenergic regulation of sleep, memory, ‘glymphatic’ flux, cerebral blood flow and stress^8–21^.

While the synthetic NA precursor droxidopa is predominantly used to treat hypotension by generating NA via peripheral DDC^22^, it also crosses the BBB and raises NA in the CNS^23–26^. The central effects of droxidopa (often co-administered with the peripheral DDC blocker carbidopa to dissociate its effect on CNS DDC^22^) have recently emerged as a focus of investigation in clinical trials for ADHD, PD and fibromyalgia pain (clinicaltrials.gov identifiers: NCT01323374, NCT02812147)^27^.

Most of these therapeutic approaches are thought to target neurons, however, early evidence from the 1960s and emerging single-cell transcriptomic studies now suggest that cells of the BBB not only have the machinery to transport, but also to generate and break down catecholamines and their precursors^28–30^. Non-neuronal (re-)uptake and metabolism of DA and NA could thus influence how DA and NA modulate neuronal circuits.

Here, we use in vivo two-photon imaging and acute cortical slices from mice and humans to characterise the neuronal, glial, and BBB-mediated uptake of various fluorescent monoamine-like substrates. Surprisingly, we found that the NA optical tracer “false fluorescent neurotransmitter 270” (FFN270)^31^ labelled nearly all capillary ECs and pericytes with significantly stronger labelling than in cortical neurons and LC axons. In contrast, labelling was absent in other non-neuronal cells and the peripheral fenestrated vasculature of the brain-bordering dura mater^32^. FFN270 uptake by capillaries was reduced with the connexin and pannexin blocker carbenoxolone and the antiretroviral protease and low-affinity catecholamine transport inhibitor lopinavir, whereas blocking high-affinity monoamine transport via DAT and NET using nomifensine did not modulate FFN270 uptake in mouse or human cortical slices. Abluminal, but not luminal, application of FFN270 labelled capillary ECs and pericytes in vivo, suggesting that uptake occurred in a directional manner from the brain to the BBB. Among key enzymes in the NA biosynthesis pathway including tyrosine hydroxylase (TH), DDC and dopamine-β-hydroxylase (DβH), we found that DDC was highly expressed in cortical capillary ECs. Using endothelial *Ddc* knockout mice combined with genetically encoded neuronal NA sensors and targeted liquid chromatography-tandem mass spectrometry (LC-MS/MS), we found that ECs generate NA sensed by cortical neurons in vivo. In the presence of the peripheral DDC blocker carbidopa, we show that endothelial *Ddc* knockout increases spontaneous movement after droxidopa treatment. These data implicate brain capillaries as specialised regulators of catecholamines, which may modulate cognitive function in health and disease.

## Results

### Fluorescent monoamine transporter substrates label capillary pericytes

Blood in arteries at the pial surface flows down penetrating arterioles (PA) into the cortex and enters a vast network of capillaries from where it exits the brain via ascending venules (AVs) that drain blood from the brain via pial veins and the dural venous sinuses (Fig. 1a). Capillaries are defined by their branching order from the PA, where the first branch from the PA is referred to as the 1^st^ order capillary, the 2^nd^ branch as the 2^nd^ order capillary from the PA and so forth (Fig. 1a-b). When capillaries cannot be traced back to the PA, capillary branch orders can also be defined by their branching from the AV (e.g. where the first branch from the AV is the 1^st^ order capillary from the AV).

The BBB is comprised of CD31-expressing ECs surrounded by NG2-expressing mural cells, including contractile cells called pericytes on capillaries and smooth muscle cells (SMCs) on PAs and arteries, as well as astrocyte endfeet that enwrap all vessels (Fig. 1a-b). Cortical capillary pericytes are close to the terminals of catecholaminergic neurons, including dense NA-releasing noradrenergic axons from the locus coeruleus^10^ and more sparse DA-releasing dopaminergic axons predominantly from the ventral tegmental area (Fig. 1b)^33–36^. Early work from the 1960s suggests capillary metabolism of catecholamines by the cerebral vasculature possibly allowing cells of the BBB to regulate brain neurotransmitter levels^28^.

To test this, we incubated live acute cortical slices with false fluorescent neurotransmitters (FFNs) of DA (FFN102)^37,38^ or NA (FFN270)^31^ to study their uptake by capillary pericytes embedded in the lectin-labelled basement membrane (Fig.1b).

While FFN102 labelled 9% of pericytes, we found that FFN270 labelled >97% of capillary pericytes with a F/F_background_ mean of 8.7±0.66 (SEM) where F is the somata FFN270 fluorescence and F_background_ is the fluorescence adjacent to labelled cells (Fig. 1c). Pericytes were also labelled by the fluorescent monoamine substrates IDT307 and ASP, which labelled 85% and 33% of pericytes, respectively (Fig. 1c). Both IDT307 and ASP are known substrates for DAT and NET, as well as various other monoamine transporters^39–46^.

In addition, to label the membrane of ECs, we co-incubated slices with an Alexa Fluor 647-conjugated antibody against CD31, also known as Platelet EC Adhesion Molecule-1 (PECAM-1). This CD31 antibody outlines ECs, which typically have elongated morphologies, unlike pericytes with ‘bump-on-a-log’ morphologies. This revealed that FFN270 filled the space within CD31-outlined EC membranes (Fig.1d: blue cross indicates where the CD31 or FFN270 fluorescent intensity line profiles were drawn across the capillary as shown in the right graph).

### FFN270 labels most endothelial cells and pericytes in acute cortical slices

To further characterize the uptake of FFN102 and FFN270 by cells of the BBB, including ECs, pericytes, and astrocytes (Fig. 1b), we applied FFN270 to acute cortical slices from *Slco1c1*-CreER Ai14 mice that have central nervous system (CNS) ECs and astrocytes labelled with tdTomato^47,48^, *Atp13a5* mice that have CNS pericytes labelled with tdTomato^49^ and NG2-DsRed mice that have pericytes, SMCs, and oligodendrocytes progenitor cells (OPC) labelled with dsRed^50^. In acute cortical slices of *Slco1c1*-CreER Ai14 mice and *Atp13a5* mice, ∼90% of capillary ECs and pericytes were labelled with FFN270, respectively, whereas no labelling of ECs and only very scarce labelling of pericytes was detected with FFN102 (Fig. 2a-d). Live high-resolution imaging (0.32 µm z-step size) of *Atp13a5*-tdTomato-labelled pericytes or *Slco1c1* Ai14-labelled ECs showed that FFN270 filled the somata of pericytes (Fig. 2c) and ECs (Supplementary Fig.1a-b), suggesting a mechanism involving uptake of FFN270 into these cells. No FFN102 or FFN270 was detected in astrocytes in acute cortical slices from *Slco1c1* Ai14 mice (Fig. 2d, Supplementary Fig. 2a-b).

**Fig. 2:**
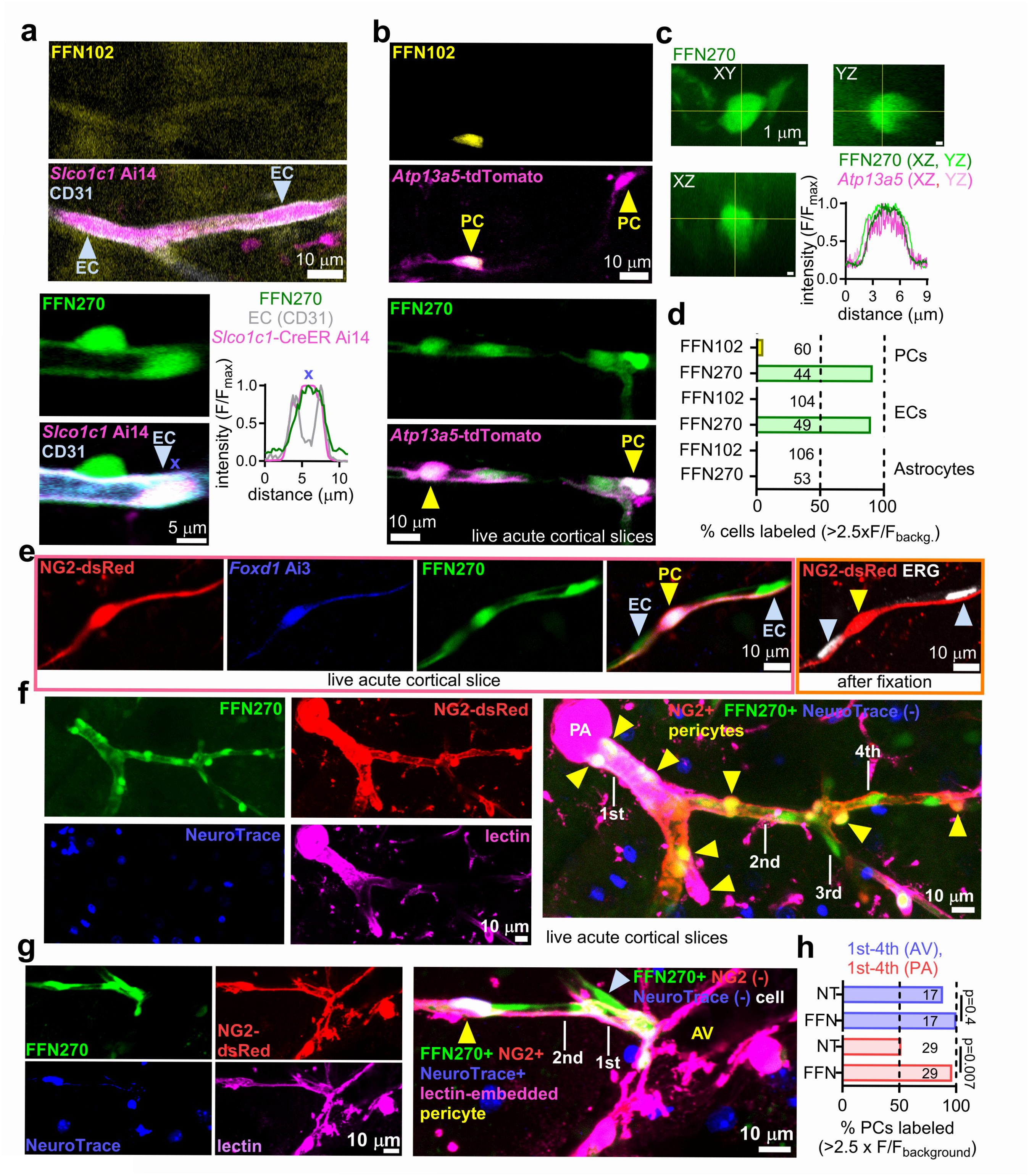
FFN270, but not FFN102 or NeuroTrace, labels capillary endothelial cells and pericytes throughout the cortical brain vasculature in acute cortical slices. **a** FFN270, but not FFN102, labels capillary ECs in *Slco1c1* Ai14 mice. Graph shows fluorescence line profile at the blue cross plotted as in Fig.1d. b FFN270, but not FFN102, labels most cortical capillary pericytes (PCs) in *Atp13a5*-tdTomato mice. **c** XY, XZ and YZ views of a pericyte in a live acute cortical slice from an *Atp13a5*-tdTomato mouse. Fluorescent overlaps of FFN270 and *Atp13a5*-tdTomato in XZ and YZ plotted as in Fig.1d. **d** Percentage of PCs, ECs and astrocytes labelled with FFN102 or FFN270 quantified from images such as shown in (a) and (b). Labelled cells were defined as cells with an FFN270 fluorescence (F) intensity >2.5-fold background fluorescence (F_backg._). From 3 female P45-49 *Atp13a5*-tdTomato mice and 1 male and 2 female P27 *Slco1c1* Ai14 mice per condition. **e** FFN270 labels ERG (-) NG2 (+) FOXD1 (+) pericytes and ERG (+) NG2 (-) FOXD1 (-) ECs. ERG (-) NG2 (-) FOXD1 (+) fibroblasts were predominantly found along arterioles and venules and not capillaries (Supplementary Fig. 1c, e). Acute cortical slice was first imaged when alive (images outline by pink box), then fixed and stained for ERG and re-imaged to visualise ECs (image outlined by orange box). **f** FFN270, NeuroTrace and lectin labelling in an acute cortical slice of a NG2-dsRed mouse. Capillary branching order from penetrating arteriole (PA) is indicated. NG2 (+) FFN270 (+) NeuroTrace (-) pericytes are indicated by yellow arrows. **g** Same as in (f) with yellow arrow indicating a NG2 (+) NeuroTrace (+) pericyte and blue arrow indicating a NG2 (-) NeuroTrace (-) cell. Capillary branching order from AV is indicated. **h** FFN labels most pericytes, whereas NeuroTrace (NT) only partially labels pericytes as quantified from images such as in (f) and (g). P values compare % pericytes labelled per stack (n=6 for 1^st^-4^th^ (PA), n=5 for 1^st^-4^th^ (AV); unpaired t-tests with Welch’s correction). From 2 female and 1 male P31-93 NG2-dsRed mice. Source data are provided as a Source Data file.

To further assess the presence of FFN270 in pericytes, ECs and fibroblasts, we live-imaged FFN270 in acute cortical slices from NG2-dsRed *Foxd1*-Cre Ai3 mice, which have *Foxd1*-expressing pericytes and fibroblasts labelled with EYFP and pericytes co-labelled with dsRed to distinguish them from NG2 (-) fibroblasts. Following live imaging of vessels, we fixed slices, stained EC nuclei with ETS-related gene (ERG)^51,52^, and re-imaged the same vessels (Fig. 2e). Consistent with our observations in *Slco1c1* Ai14 and *Atp13a5*-tdTomato mice, we found that FFN270 colocalized with ERG (+) FOXD1 (-) NG2 (-) ECs and FOXD1 (+) NG2 (+) ERG (-) pericytes (Fig. 2e, Supplementary Fig. 1c-e). Notably, FFN270 did not label the majority of FOXD1 (+) NG2 (-) ERG (-) fibroblasts, which were predominantly observed along arterioles and venules (Supplementary Fig. 1c, e). In vessels throughout the cortical vasculature including PAs, AVs and 1^st^-4^th^ branch order capillaries (from the PA or AV), we confirmed that ERG specifically labels ECs and not mural cells or fibroblasts (Supplementary Fig.1f).

Previous work identified the Nissl dye NeuroTrace (NT) as a marker for a subset of pericytes in vivo^53^. Comparing the labelling of lectin and NG2-labelled pericytes with NT to that of FFN270 in live acute cortical slices from NG2-dsRed mice, we found that while NT and FFN270 labelled >88% of 1st-4th order pericytes counting capillary branches from the AV, NT labelled only 51.7% whereas FFN270 labelled 96.6% of the 1st-4th order pericytes counting capillary branches from the PA (Fig. 2f-h). Thus, while FFN270 is not a pericyte- or EC-specific dye and relies on co-labeling with other vascular markers such as NT for reliable cell identification, it labels the majority of cortical capillary pericytes and ECs, thus implicating the microvasculature in monoamine handling.

### FFN270 uptake occurs in a compartmentalised manner and from the abluminal side of ECs in vivo

To test the EC-mediated uptake of FFN270 via transport mechanisms on the luminal side of the BBB in vivo where ECs interface with the blood (Fig. 1b), we performed in vivo two-photon imaging during retro-orbital (r.o.) injection of FFN270 into the blood in *Slco1c1*-CreER Ai14 mice. Following injection, FFN270 transiently peaked in concentration in the capillary lumen without any uptake into ECs (Fig. 3a-b). Consistent with FFN270 not entering or crossing ECs, we also did not detect any FFN270 labelling of pericytes in *Atp13a5*-tdTomato mice given FFN270 by r.o. injection (Fig. 3a-b). These data suggest an absence of FFN270 uptake mechanisms on the luminal side of ECs in vivo, although the short duration and low concentration of FFN270 exposure via the blood may limit uptake by vascular cells.

**Fig. 3:**
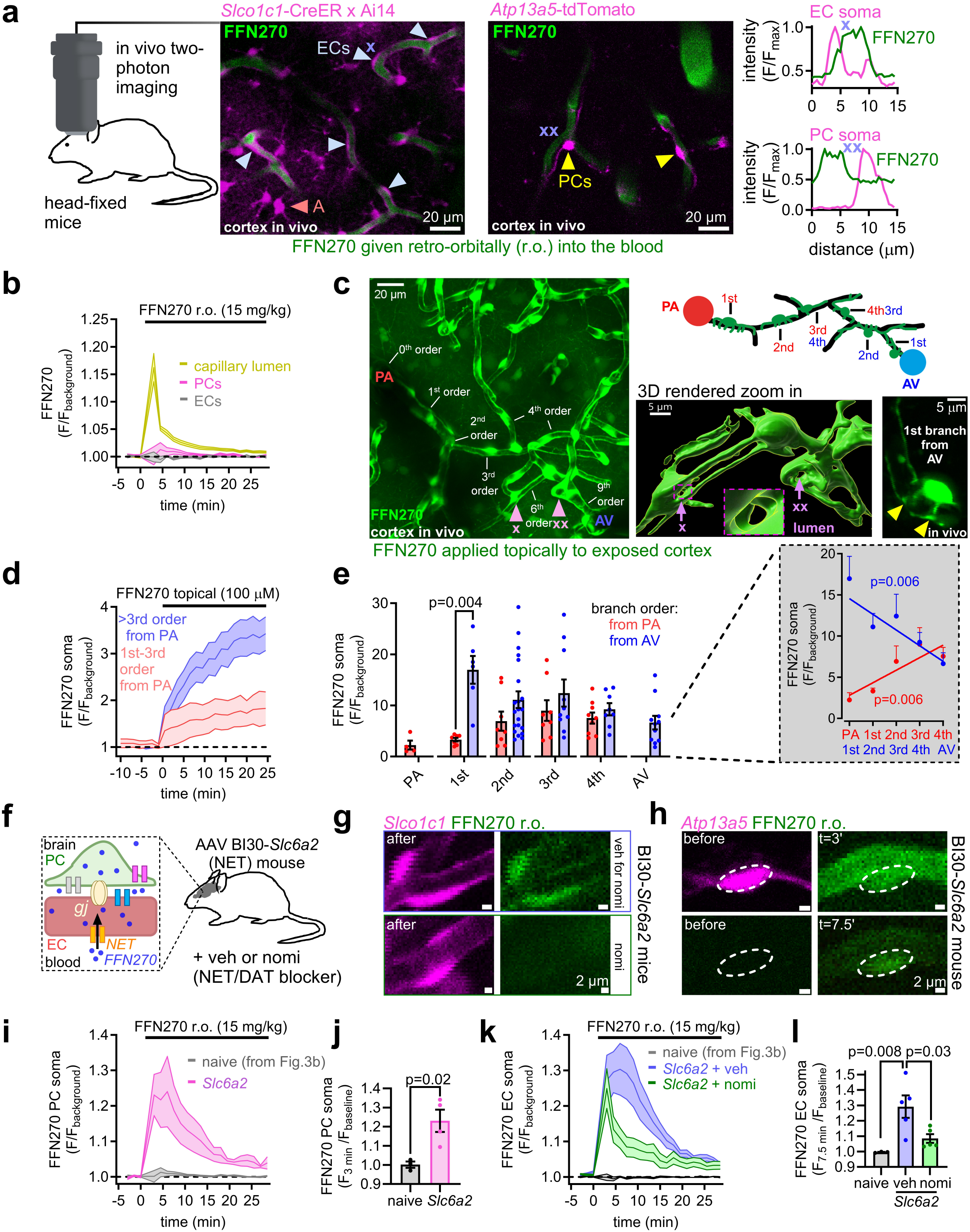
FFN270 uptake by ECs and pericytes occurs in a compartmentalised manner via the abluminal side of the BBB in vivo. **a** In vivo two-photon imaging in the cerebral cortex of head-fixed *Slco1c1*-CreER Ai14 or *Atp13a5*-tdTomato mice following r.o. FFN270 injection. Right graphs: fluorescence line profiles measured across vessels at the blue single or double cross (see Fig.1d). **b** FFN270 fluorescence in the capillary lumen, PC or EC somata as a function of time quantified from images such as shown in (a). From 2 male and 1 female P68 *Slco1c1*-CreER Ai14 and 3 female P134 *Atp13a5*-tdTomato mice. **c** FFN270 applied topically to the exposed barrel cortex (Supplementary Video <u>1</u>). Left image: branch order from PA. Middle image zoom-in: 3D rendering of FFN270-labelled processes (magenta arrows). Right image: processes (yellow arrows). **d** Topical application of FFN270 to the exposed cortex labels ECs and pericytes on 1^st^-3^rd^ order and >3^rd^ order capillaries. Quantification was performed following maximum intensity projection of z-stack, which reduced F/F_backg._ compared to quantification in a single plane as in (e). **e** FFN270 labelling of ECs and PC somata increases with increasing branching order from the PA (quantified in single plane). Bar graph p value: unpaired t-test, Welch correction (1^st^ order capillaries, n= 6 (from AV), n= 7 (from PA)). Right shaded graph: data in (e) replotted. P values: linear regression, slope versus zero. From 3 male and 2 female P22-P303 NG2-dsRed or wild-type mice. **f** Mice transduced with endothelial-targeting AAV BI30-*Slc6a2* received FFN270 r.o. ±NET/DAT blocker nomi. **g-l** *Slco1c1*-CreER Ai14 mice (g) or *Atp13a5*-tdTomato mice (h) that received AAV BI30-*Slc6a2* show FFN270 uptake by PCs and ECs unlike naïve mice (i-l). Nomi blocks the sustained FFN270 uptake (k-l). (j) P value: unpaired t-test compares N=3 naïve mice (from Fig.3b) to N=4 *SLC6A2*-transduced *Atp13a5*-tdTomato mice (1 male, 3 female P56-129). (l) P values: one-way ANOVA, Dunnett’s test, with N=3 naïve mice (from Fig.3b), N=5 veh-treated and N=5 nomi-treated *SLC6A2*-transduced *Slco1c1*-CreER Ai14 mice (5 male, 5 female P78-124). Error bars show +/- SEM. Source data are provided as a Source Data file.

We next investigated uptake mechanisms on the abluminal side of the BBB by applying FFN270 topically to the exposed cerebral cortex in vivo following removal of the overlying dura. This revealed rapid uptake of FFN270 into pericytes and ECs (Fig. 3c-d, Supplementary Video <u>1</u>). This FFN270 labelling of vascular cells increased with increasing branching order from the PA and decreased from the 1^st^ to 4^th^ branch order from the AV (Fig. 3e). Significantly greater FFN270 uptake was detected in 1^st^ order capillaries from the AV compared to 1^st^ order capillaries from the PA (Fig. 3e). FFN270 uptake in vivo was lowest in PAs (Fig. 3e).

The lack of luminal and presence of abluminal FFN270 uptake detected may reflect ECs being exposed to lower luminal than abluminal concentrations of FFN270 and for shorter durations. To test whether luminal FFN270 uptake occurs under the tested exposure conditions in the presence of an established FFN270 transporter, we developed an adeno-associated virus (AAV) using the BI30 capsid with tropism for CNS ECs^54^ to ectopically express NET (*Slc6a2*) in cortical ECs (Fig. 3f). NET is known to transport FFN270 in neurons^31^. After transducing *Slco1c1*-CreER Ai14 or *Atp13a5*-tdTomato mice with AAV BI30-*Slc6a2* (r.o., see methods), we performed in vivo two-photon imaging following administration of FFN270 into the blood (r.o.) at the same dose as for naïve mice. This revealed a large and sustained increase in FFN270 uptake by ECs and pericytes in AAV BI30-*Slc6a2* transduced compared to naïve mice (Fig. 3g-j). Pre-treatment with the competitive DAT and NET blocker nomifensine^55^ (nomi, 20 mg/kg, i.p.) attenuated FFN270 uptake in AAV BI30-*Slc6a2* transduced mice (Fig. 3g, k-l) suggesting that FFN270 enters ECs via NET after which it is transferred to pericytes possibly via mechanisms that could involve gap junctions or efflux transporter-mediated secretion through unresolved mechanisms (Fig. 3f). In control experiments using Ai14 mice injected with AAV BI30-Cre (r.o.) to drive the expression of tdTomato in Cre-transduced cells, we found that the BI30 capsid efficiently targets the cortical vasculature without transducing CD13-labelled pericytes (Supplementary Fig. 3). These data are consistent with an abluminal mechanism of FFN270 transport in the absence of AAV-induced endothelial NET expression. While ectopic NET expression demonstrates the capacity for luminal FFN270 uptake, it does not identify the transport mechanism operating in untransduced ECs or exclude low levels of luminal uptake via alternative pathways that are below the detection limit of our two-photon imaging setup.

### FFN270 labelling is enriched in pericytes compared to SMCs, neurons and astrocytes in vivo

We next characterised the presence of FFN270 in SMCs, neurons and glia. In the cortex of NG2-dsRed mice in vivo, we found that FFN270 labelling was low or absent in pial veins and SMCs of PAs and pial arteries (Fig. 4a-b, d). A similar lack of FFN270 labelling by SMCs was detected in pial arteries and PAs of acute cortical slices from NG2-dsRed mice (Fig. 2f, Supplementary Fig. 1c) and *Tagln*-Cre Ai14 mice, which have *Tagln*-expressing SMCs labelled with tdTomato (Supplementary Fig. 2c-f). FFN102 was also absent in cortical astrocytes and SMCs (Supplementary Fig. 2a, g). In the cortex in vivo, FFN270 also labelled the varicosities (V) of presumed LC axons and the somata of presumed cortical neurons, albeit with 3.8- and 3.5-fold lower labelling intensity than in pericytes, respectively (Fig. 4c, Supplementary Video <u>2</u>). Consistent with the lack of FFN270 labelling in astrocytes in acute cortical slices of *Slco1c1* Ai14 mice (Fig. 2d, Supplementary Fig.1a, Supplementary Fig. 2b), we did not detect any FFN270 co-localising with the somata or endfeet of SR101-labelled astrocytes in vivo (Fig. 4d-f, Supplementary Video <u>3</u>).

**Fig. 4:**
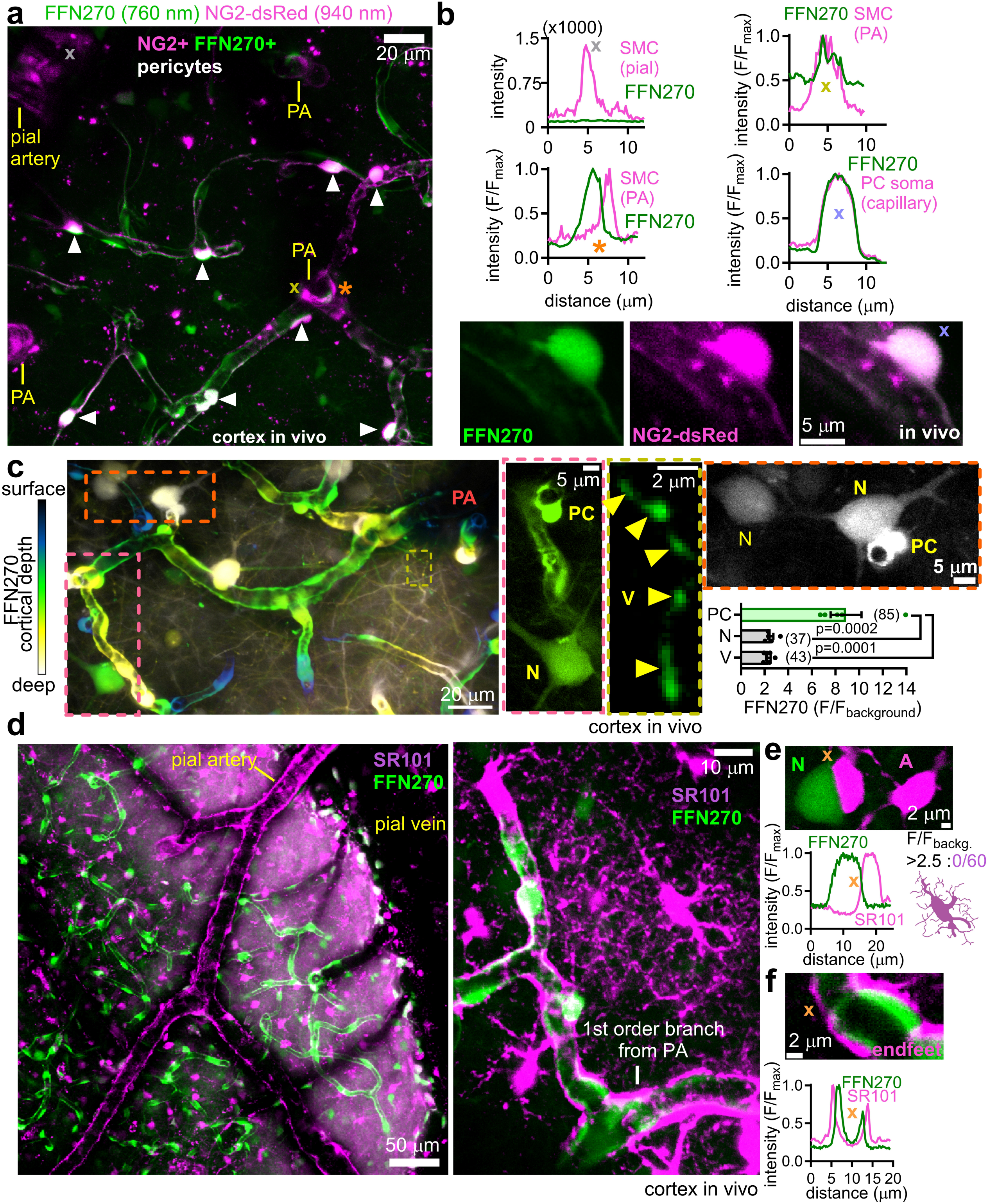
In vivo FFN270 labelling is enriched in capillary pericytes compared to smooth muscle cells, neurons and astrocytes. **a** In vivo two-photon imaging in the cerebral cortex of head-fixed NG2-dsRed mouse after topical application of FFN270 (z-projection). To optimise excitation of FFN270 and dsRed, imaging was performed at 760 and 940 nm, respectively, after which images were re-aligned to correct for xy shifts between acquisitions at both wavelengths. White arrows indicate pericytes. **b** Fluorescence intensity profiles of FFN270 and NG2-dsRed across the pericyte soma (measured at the blue cross in the bottom image) and across SMCs in (a) of pial artery (grey cross) and PA (olive-yellow cross and orange asterisk). Intensity values are normalised as described in Fig. 1d except for top left graph for which the raw intensity line profile was plotted. **c** In vivo two-photon imaging of FFN270 colour-coded by depth in the mouse cortex (see also Supplementary Video <u>2</u>). Magenta, green and orange boxes show zoom-in images of FFN270 labelling of capillary pericyte (PC), TH axon varicosity-like structures (V) and cells with neuronal (N)-like morphologies, respectively. Bar graph quantifies FFN270 intensity in PC, N or V. P values from one-way ANOVA with Dunnett’s multiple comparison test with each point showing the average per mouse (N=5 per condition: 3 male and 2 female P22-P303 NG2-dsRed or wild-type mice). **d-f** FFN270 labels neurons and capillary-associated cells but shows no overlap with pial arteries, pial veins and SR101-labelled astrocytes in vivo. **e** Astocyte (A) and neuron (N) somata. The orange cross indicates where the FFN270 and SR101 intensity profiles were plotted as described in Fig.1d. The FFN270 fluorescence intensity did not exceed 2.5-fold that of background in 60 astrocytes quantified from 2 male P31-32 wild-type mice. **f** Astrocyte endfeet adjacent to FFN270-labelled vessel. The orange cross indicates where the FFN270 and SR101 intensity profiles were plotted as described in Fig.1d. Error bars show +/- SEM. Source data are provided as a Source Data file.

FFN270 uptake into myeloid cells and other glial cells was assessed using acute cortical slices from *Cx3cr1*-GFP mice that have microglia and macrophages labelled with GFP^56^, *Pf4*-Cre x mT/mG mice that have perivascular macrophages (PVMs) labelled with eGFP^57^ and NG2-dsRed mice that have OPCs labelled with dsRed^50^. Notably, no FFN270 colocalization was detected in microglia, PVMs, or OPCs (Supplementary Fig. 4a-c). Contrary to the brain vasculature, no FFN270 labelling was detected in pericytes of the peripheral fenestrated vasculature^27^ of the brain bordering dura mater (Supplementary Fig. 4d)^32^. FFN270 was also absent in ECs of dural capillaries, arterioles, venules and the venous sinuses (Supplementary Fig. 4e-f). Pericytes and ECs of the brain, but not the periphery, thus appear to be specialised in FFN270 uptake.

### FFN270 uptake by pericytes and ECs is conserved in the developing and adult human cortex and occurs by a mechanism independent of NET and DAT

We next tested whether FFN270 uptake by ECs and pericytes is conserved in the human cortex. In 8 male and 7 female glioma or epilepsy patients undergoing neurosurgery (4 months to 65-years of age), cortical tissue was resected from a site distal to the seizure focus or glioma and immediately dropped into ice-cold oxygenated transport solution prior to being transferred to aCSF for live incubations with FFNs followed by live imaging or transient fixation prior to imaging (Fig. 5a and see Methods). Consistent with the labelling pattern observed in mice (Fig. 1-2), we found that in age-matched patients, FFN270, but not FFN102, co-localised with the majority of lectin-labelled pericyte somata - 98% versus 16%, respectively (Fig.5b-d). ERG staining of CD31-outlined ECs also showed strong co-localisation of FFN270 with ERG in xy, xz and yz planes (Fig. 5e-g). A similar co-localisation with FFN270 was identified for lectin-embedded pericytes (Fig. 5h), suggesting that both ECs and pericyte take up FFN270. All ECs that were imaged 1 hour after FFN270 incubation and re-imaged to confirm their identities via ERG staining were labelled with FFN270 (Fig.5i-j, Supplementary Fig. 5d). In live-imaged tissue from four patients, FFN270 similarly labelled ECs and pericyte, however, FFN270 appeared to show more enhanced cytoplasmic labelling away from somata along the length of capillaries (Fig.5k) compared to tissue transiently fixed in paraformaldehyde prior to imaging (Fig. 5b, e). While fixation after live incubations with FFN270 appeared to reduce labelling as a function of distance from PC and EC somata (Fig. 5k, Supplementary Fig. 5a), we observed similar FFN270 labelling directly after fixation compared to 48-72 hours after fixation and staining for ERG (Supplementary Fig. 5b). Transient tissue fixation therefore appears to alter the subcellular distribution of FFN270.

**Fig. 5:**
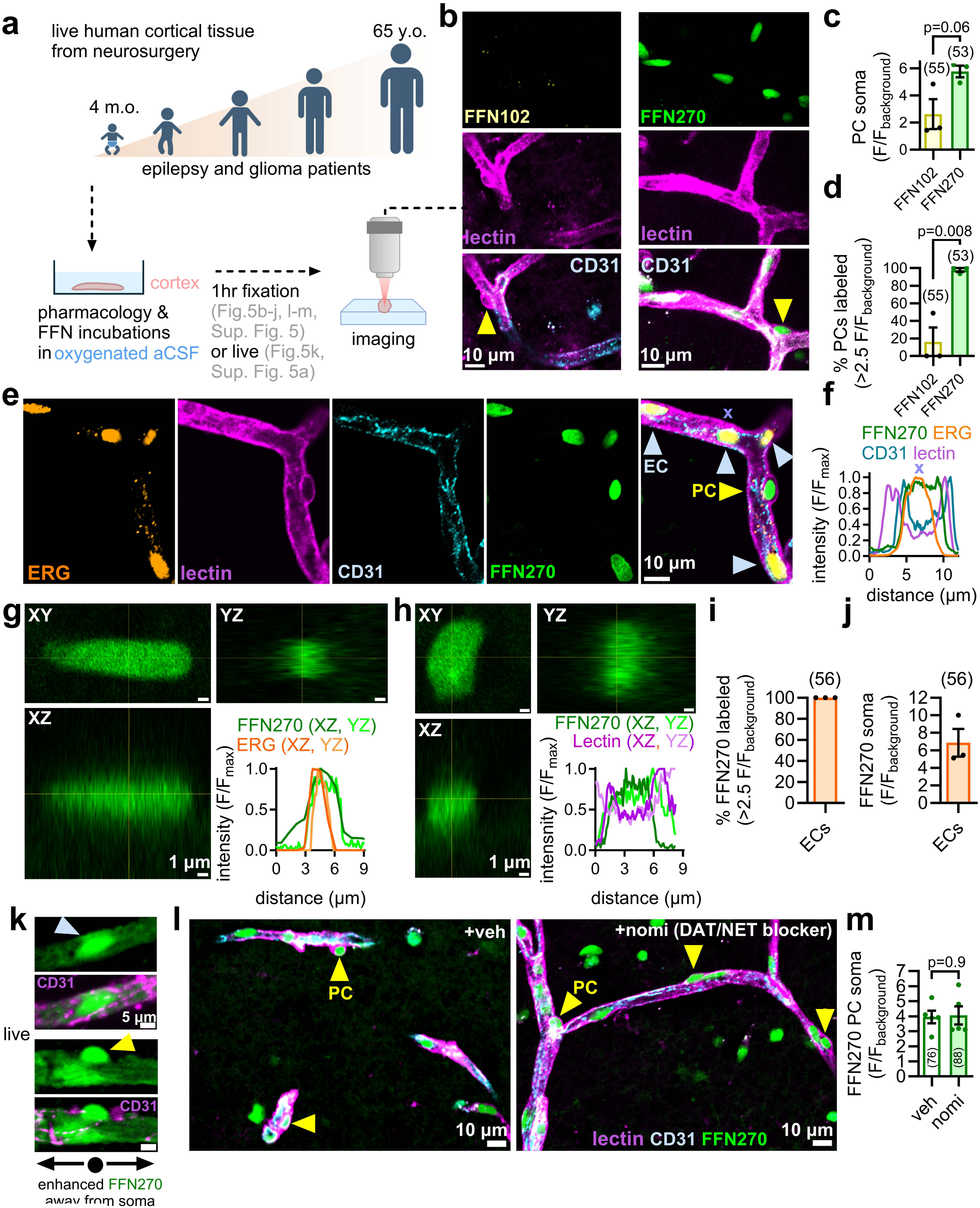
FFN270 labels human ECs and pericytes. **a** Live human cortical tissue resected from epilepsy or glioma patients transported to the lab in oxygenated ice-cold transport solution and live incubated in aCSF with FFNs, lectin (labelling PCs) and fluorescently-conjugated CD31 antibody (labelling ECs). After 1 hour of incubation, tissue was washed and imaged live or fixed for 1 hour prior to imaging FFN uptake into vascular cells. In a subset of experiments, tissue was live incubated with the DAT/NET blocker nomi or its vehicle for 1 hour prior to 1 hour live incubation with FFN270 in the continuous presence of nomi or vehicle (see panel l-m). To confirm the identity of mural cells and ECs, some tissue was stained for ERG and re-imaged (panel e). Patients were 4 months (m.o.) – 65 years old (y.o.) and included 8 males (16.2 ± 7.7 y.o. (mean, ±SEM)) and 7 females (9.8 ± 2.9 y.o.). Created in BioRender. Korte, N. (2026) https://BioRender.com/adlcna8. **b-d** FFN270, but not FFN102, labels most human cortical PCs. (b) Lectin-embedded PC somata (yellow arrows). (c-d) Quantification of FFNs in PC somata. 3 female 13 m.o.-22 y.o. patients (points show mean for each patient; top of bars state PC numbers analysed). P values: (c) unpaired t-test, (d) unpaired t-test, Welch correction. **e-f** FFN270 labels ERG-stained capillary ECs. Cross indicates where across the capillary the fluorescent profiles of ERG, lectin, CD31 and FFN270 were obtained as described in Fig.1d. **g-h** FFN270-filled EC (g) and PC (h) labelled with ERG and lectin, respectively. **i-j** FFN270 labels all capillary ERG+ ECs. 1 female (14 y.o.) and 2 male (2-8 y.o.) patients. Capillaries were first imaged immediately after fixation to quantify FFN270 in ECs, and then re-imaged to confirm the identify of ECs via ERG staining. **k** Live-imaged FFN270 appears to show enhance cytoplasmic spread away from endothelial (blue arrow) and pericyte (yellow arrow) somata. **l-m** Nomi does not block FFN270 uptake by human cortical pericytes. 1 female (10 y.o.) and 4 male (4 m.o. – 65 y.o.) patients. P value: unpaired t-test. Error bars show +/- SEM. Source data are provided as a Source Data file.

In a subset of 5 age-matched patients, we measured FFN270 uptake by cortical pericytes treated with the DAT and NET blocker nomifensine^55^, or its vehicle. This revealed that the pericyte-mediated uptake of FFN270 was not modulated by nomifensine treatment in live human cortical tissue (Fig. 5l-m). Thus, while nomifensine blocks FFN270 uptake by LC axons in the mouse cortex and in HEK cells expressing human NET^31^, our data suggests that FFN270 uptake by human pericytes occurs by a mechanism independent of NET and DAT. These data are consistent with lack of DAT and NET expression in mouse and human pericytes^30,58^.

While FFN270 labelling of untreated or vehicle-treated cortical ECs and pericytes was detected in all patients, the magnitude of the uptake was variable between patients, possibly reflecting differences in age, sex, cortical region, underlying disease, and capillary branching order (which could not be traced back to arterioles or venules) (Supplementary Fig. 5c, e). These data suggest a conserved mechanism of catecholamine uptake by cerebral pericyte and ECs in mice and humans.

### Blocking low-affinity catecholamine transporters, gap junctions and efflux transporters modulates cerebrovascular FFN270 uptake

Consistent with our findings in human cortex (Fig. 5l-m), we detected no difference in FFN270 uptake by mouse cortical pericytes or ECs treated with vehicle or nomifensine (Fig. 6a-b). However, the length of 3D-traced LC axons identified by punctate FFN270 labelling of presumed axon varicosities was strongly reduced (Fig. 6a, c), suggesting that nomifensine blocks LC neuron-mediated FFN270 uptake, as previously reported^31^. Given that pericyte-mediated FFN270 uptake occurs by a mechanism distinct from neuronal high-affinity uptake via DAT/NET, we next blocked low-affinity transport with the clinically used antiretroviral protease inhibitor lopinavir^39^. In acute cortical slices, lopinavir (40 µM) reduced the pericyte- and endothelial-mediated FFN270 uptake by 53.7% and 44.6%, respectively, compared to vehicle-treated slices of age-matched mice (Fig. 6d-e). FFN270 uptake by pericytes thus occurs, at least in part, via a lopinavir-sensitive mechanism.

**Fig. 6:**
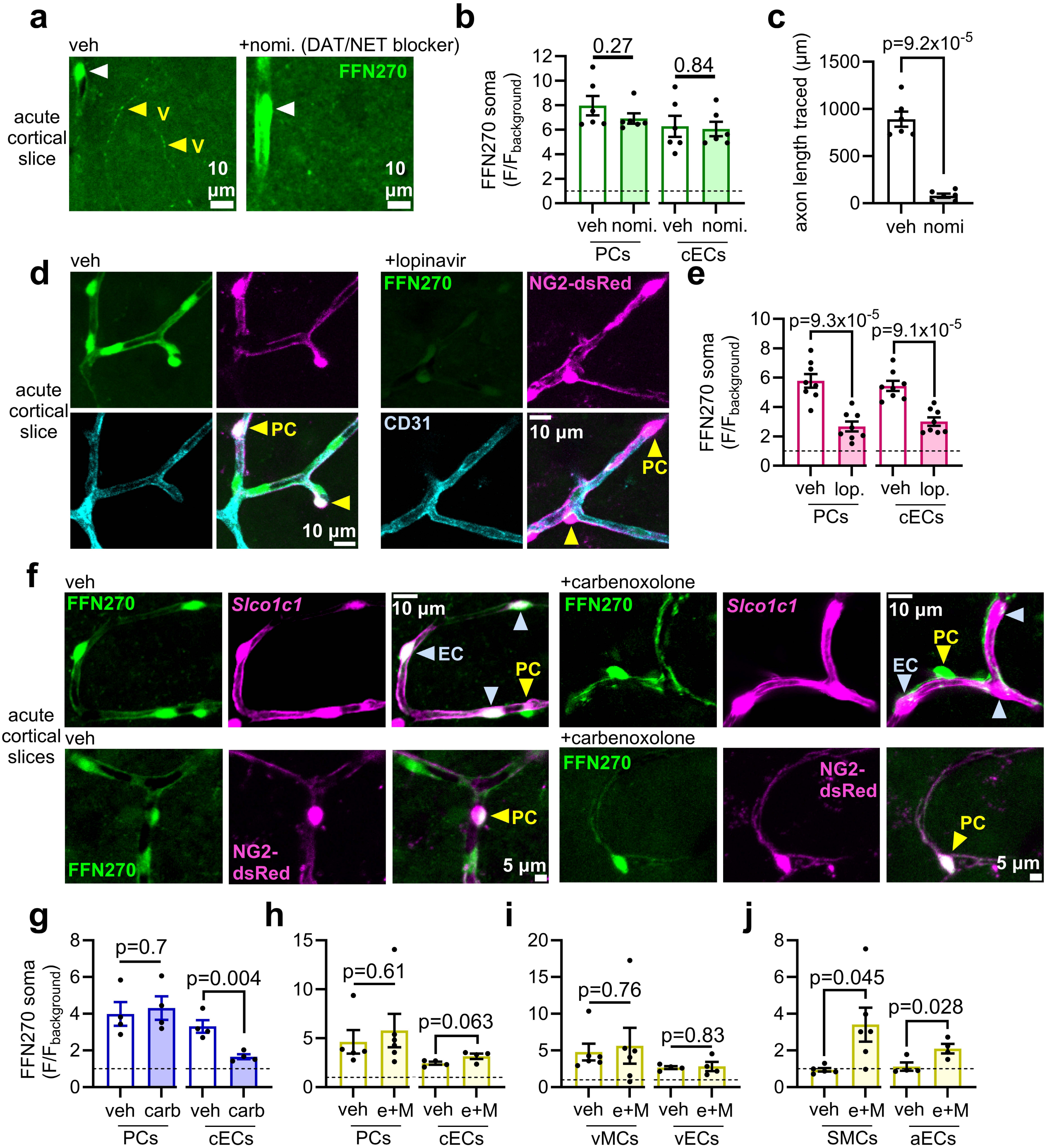
FFN270 labels mouse cortical pericytes and cECs by a lopinavir- and carbenoxolone-sensitive mechanism that is independent of DAT, NET and ABC transporters. **a** Nomi blocks uptake of FFN270 by axon varicosities (V), but not capillaries (white arrows). **b-c** Nomi does not block FFN270 uptake by PCs or cECs (b) but significantly reduces uptake into axon varicosities 3D traced in the cortex of 6 P22-P73 NG2-dsRed mice per condition (5 males, 1 female) (c). Total axon length traced was 10695 µm for vehicle and 956 µm for nomi from 12 image stacks per condition with each stack 425x425x20 µm in size. P values: (b) unpaired t-tests, (c) unpaired t-test, Welch correction. **d-e** Lopinavir, which blocks various low-affinity monoamine transporters, reduces FFN270 uptake by cortical PCs and cECs in 8 P22-P322 NG2-dsRed mice per condition (2 males, 6 females). P values: unpaired t-tests. **f-g** Carbenoxolone (carb) reduces FFN270 labeling of cECs but not PCs as quantified in (g) from images as shown in (f). 4 female P55-P271 mice per condition. P values: unpaired t-tests. **h-j** FFN270 labelling after blocking ABC transporters with MK-571 and elacridar (e+M) is increased in arteriole ECs (aECs) and SMCs (j), but unchanged in PCs/cECs (h) and venule mural cells (vMCs)/ECs (vECs) (i) in 3 male and 3 female P61-P213 NG2-dsRed mice. P values: (h-i, and j: aECs data) unpaired t-tests. (j) Unpaired t-test with Welch’s correction (j: SMCs data). Error bars show +/- SEM. Source data are provided as a Source Data file.

While lopinavir may inhibit a wide range of monoamine transporters that are yet to be identified, it is a highly potent blocker of the plasma monoamine transporter (PMAT, encoded by *Slc29a4*) (IC50 = 1.4 µM)^39^ -a major low-affinity monoamine transporter of the CNS^59^. However, in acute cortical slices of *Slc29a4* knockout mice^59^, we did not detect any difference in FFN270 uptake by cortical pericytes or ECs compared to those from age-matched littermate controls (Supplementary Fig. 6a-b). Furthermore, using RNAscope in wild-type and *Slc29a4* KO mice, we found that *Slc29a4* was highly expressed in the choroid plexus (as has been previously reported^59^), but not in the vasculature of the cerebral cortex (Supplementary Fig. 6c-d). These data are consistent with lopinavir reducing FFN270 uptake by a PMAT-independent mechanism.

Because ECs and pericytes are coupled via connexin gap junctions that may facilitate transfer of monoamines between both cell types^60,61^, we assessed whether pannexin and connexin block with carbenoxolone modulates the endothelial and pericyte-mediated FFN270 uptake in acute cortical slices. This revealed that carbenoxolone reduced FFN270 uptake by ECs without modulating FFN270 uptake by pericyte (Fig. 6f-g). Since gap junctions are speculated to be enriched near pericyte somata where most membranous contacts between pericytes and ECs occur^62^, we next quantified the intensity of endothelial FFN270 labelling as a function of distance from pericyte somata. However, we found no change in endothelial FFN270 labelling intensities at and away from pericyte somata (Supplementary Fig. 7a). Conversely, FFN270 labelling intensities did not differ for pericyte somata at or away from EC somata (Supplementary Fig. 7b).

To test mechanisms of FFN270 efflux, we next used elacridar and MK-571 (e+M) to block major endothelial and mural cell-expressed ATP Binding Cassette (ABC) efflux transporters including p-glycoprotein (ABCB1), breast cancer resistant protein (ABCG2) and multidrug resistance-associated proteins (ABCC1, 2, 4)^29^. This did not modulate labelling of FFN270 in capillary ECs (cEC) and pericytes (Fig. 6h) or venule mural cells (vMCs) and ECs (Fig. 6i), however, it significantly increased labelling of arteriole ECs (aECs) and SMCs (Fig. 6j, Supplementary Fig.7c). In acute cortical slices, FFN270 labelling of arterioles thus appears to depend on both efflux and influx pathways.

### Endothelial DDC-mediated noradrenaline synthesis is sensed by cortical neurons and modulates locomotion after droxidopa

Around the time that levodopa was first used to treat Parkinson’s disease^4,63^, it was suggested that capillaries may not only have the machinery to transport, but also to generate catecholamines from their precursors^28^. We thus used histochemistry, transgenic reporter labelling and RNAscope to examine the enzymes that generate DA and NA (Fig.7a, top left). While there was no cerebrovascular expression of TH, converting tyrosine (tyr) to levodopa (lev), or DβH, converting DA to NA, we found that capillary ECs but not pericytes strongly expressed *Ddc*, which can convert both levodopa to DA and droxidopa to NA (Fig. 7a, Supplementary Fig. 8a-b).

**Fig. 7:**
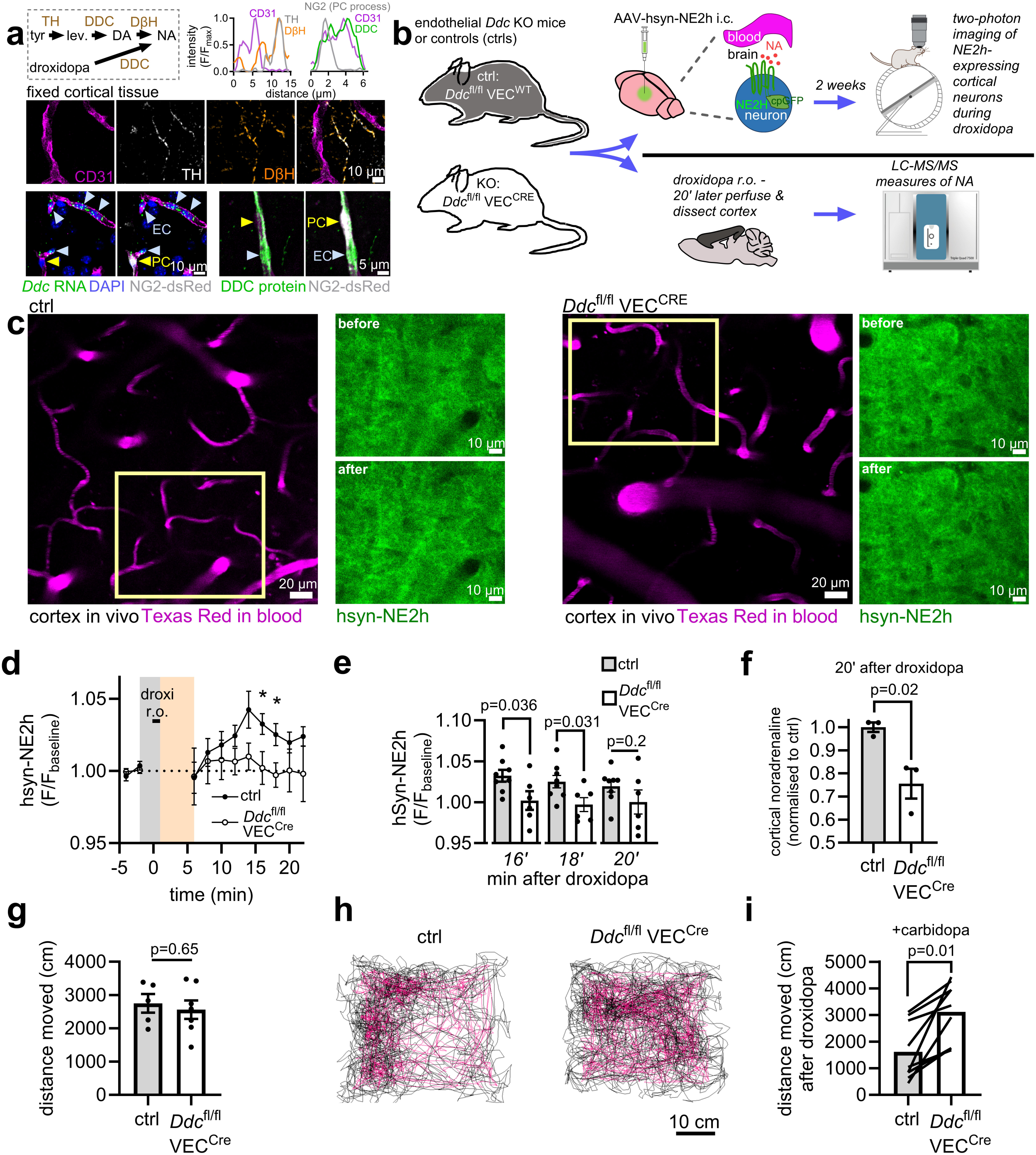
Endothelial DDC generates noradrenaline and limits locomotion after droxidopa. **a** (Top pathway) The rate-limiting enzyme TH converts tyrosine (tyr) to levodopa (lev) after which lev is converted to DA via DDC. In DβH-expressing LC neurons, DA is further converted into NA via DβH. The synthetic NA precursor droxidopa bypasses TH and DβH and is converted directly to NA via DDC. (Top histology panel) TH and DβH are absent in cortical capillaries. (Bottom panel) *Ddc* mRNA and DDC protein are highly expressed in cortical cECs (cyan arrows) as confirmed via RNAscope (bottom left two images) and immunohistochemistry (bottom right two images). PCs (yellow arrow) lack DDC. See Supplementary Fig. 8. **b** Endothelial *Ddc* knockout (KO) mice were generated by crossing *Ddc*^fl/fl^ mice with VEC^Cre^ mice. *Ddc*^fl/fl^ mice lacking Cre were controls (ctrls). Mice were split into two groups: i) underwent an i.c. injection of the neuronally-expressed NA sensor AAV-hsyn-NE2h for in vivo two-photon imaging of cortical NE2h via a cranial window during r.o. droxidopa treatment, ii) were cardiac perfused 20 minutes after r.o. droxidopa treatment and cortices were extracted for NA LC-MS/MS measures. **c** In vivo two-photon imaging of Texas red (injected r.o. as an anatomical landmark) and NE2h in the cortex of awake ctrl and *Ddc*^fl/fl^ VEC^Cre^ mice before and after droxidopa treatment. **d-e** Timecourse of droxidopa-evoked change in NE2h fluorescence (d) with averages for individual mice for 16-, 18- and 20-minute timepoints (e). 6 male and 8 female P92-P214 mice. P values: unpaired t-tests, p<0.05 =*. **f** Cortical NA concentration 20 minutes after droxidopa treatment. 3 male and 3 female P47 mice. P value: unpaired t-test. **g** Endothelial *Ddc* KO does not modulate distance moved in 15-min open field test. 6 male and 6 female untreated P38-P68 mice. P value: unpaired t-test. **h-i** Representative traces (h, black=nose-point, magenta=centre point) and quantification (i, connecting lines=littermates) of ctrl vs. *Ddc*^fl/fl^VEC^Cre^ mice treated with carbidopa followed by droxidopa prior to a 1-hour open field test. 16 male and 2 female P86-P171 mice. P value: unpaired t-test. Error bars show +/- SEM. Source data are provided as a Source Data file.

To test if ECs can also synthesise NA from exogenous droxidopa via DDC, we thus generated endothelial *Ddc* knockout (KO) mice by crossing VEC^CRE^ mice to *Ddc*^fl/fl^ mice (Fig. 7b). As expected, DDC was largely absent in the cortical vasculature of *Ddc*^fl/fl^ VEC^CRE^ mice or *Ddc*^fl/fl^ mice injected with BI30-Cre AAV (Supplementary Fig. 8c-e).

To visualize changes in NA concentrations sensed by cortical neurons in real-time in vivo, we next injected ctrl or *Ddc*^fl/fl^ VEC^CRE^ mice intracortically (i.c.) with an AAV that drives the expression of a fluorescent NA sensor (hsyn-NE2h^64^) on the membrane of cortical neurons (Fig. 7b-c, also see Methods). Following a baseline recording of NE2h, mice were transiently anesthetised with 3% isoflurane (iso), r.o. injected with droxidopa (droxi, grey shaded) and allowed to recover from anaesthesia for ∼4 min (orange shaded) prior to continued imaging (Fig. 7d). This revealed that, in ctrl mice, droxidopa evoked a 2.5-4.2% increase in NE2h signal that was significantly reduced in *Ddc*^fl/fl^ VEC^CRE^ mice at 16 and 18, but not 20 minutes following droxidopa treatment (Fig.7c-e, changes in NE2h fluorescence shown as heatmaps in Supplementary Fig. 9a). The droxidopa-evoked NA rise sensed by cortical neurons is thus at least partially driven by endothelial DDC.

To measure changes in NA levels both intra- and extracellularly, we additionally performed LC-MS/MS measures of NA in isolated cortices from mice that were cardiac perfused 20 min after droxidopa treatment in vivo (Fig. 7b, lower panel). Consistent with endothelial DDC generating NA, we detected a 24.5% decrease in cortical NA levels in *Ddc*^fl/fl^ VEC^CRE^ mice compared to ctrl mice (Fig. 7f). At 20 min, NA is therefore increased in cortex without being significantly more sensed by neurons in droxidopa-treated ctrl compared to *Ddc*^fl/fl^ VEC^CRE^ mice (Fig.7e-f). NA may thus be retained within endothelial cells, pericytes or the perivascular space, as well as released onto cortical neurons in a time- and possibly concentration-dependent manner. The route of endothelial DDC-derived NA release remains to be established.

Since cortical NA levels are closely linked to locomotor arousal^64–66^, we next traced the spontaneous movement of ctrl and *Ddc*^fl/fl^ VEC^CRE^ mice in an open field arena. This showed no difference in locomotion over 15 min between untreated ctrl and *Ddc*^fl/fl^ VEC^CRE^ mice (Fig. 7g). However, in a cohort of 18 mice (9 ctrls and 9 *Ddc*^fl/fl^ VEC^CRE^ mice) treated with the peripheral DDC blocker carbidopa followed by droxidopa (see Methods), we detected a significant increase in distance moved over 1 hour in all *Ddc*^fl/fl^ VEC^CRE^ mice compared to their littermate ctrls, all of which were matched for age, sex, time of droxidopa treatment and batch of droxidopa (Fig. 7h-i, lines between bars connect data points from littermates). Mouse weights were similar between control and *Ddc*^fl/fl^ VEC^CRE^ mice (Supplementary Fig. 9b).

To assess anxiety-like behaviour, we further quantified the spatial preference of mice for the centre compared to the periphery of the arena following carbidopa and droxidopa treatment (see Methods). While this revealed an increase in the number of centre entries for *Ddc*^fl/fl^ VEC^Cre^ mice, we did not detect any difference in centre time quantified as a percentage of total time spent in the arena (Supplementary Fig. 9c-d). Similarly, movement and occupancy time quantified as a function of distance from arena centre in 2 cm increments (across a 12 x 12 grid) did not differ for *Ddc*^fl/fl^ VEC^Cre^ mice compared to controls when normalised to total movement and time, respectively (Supplementary Fig. 9e-g). In *Ddc*^fl/fl^ VEC^Cre^ mice, movement is thus increased without a change in the spatial distribution of movement in the arena.

## Discussion

Catecholamines released en passant from axon varicosities diffuse up to 100 µm away from their release sites, modulating neuronal circuits in a process referred to as volume transmission^67,68^. This slow, extrasynaptic transmission allows catecholamines to evoke tonic changes in neural excitability across large neural networks, and to modulate the activity of non-neuronal cells, including astrocytes, microglia, and vascular cells, with DA acting on D1-5 receptors and NA acting on α and β adrenergic receptors. Volume transmission of DA and NA is temporally and spatially controlled by neuronal re-uptake mechanisms via DAT, NET, and possibly the serotonin transporter (SERT), allowing DA and NA to be loaded into synaptic vesicles via the vesicular monoamine transporter (VMAT2) for storage and recycling, or to undergo degradation in the cytoplasm^67,69–74^.

However, ECs and pericytes of the BBB also express various catecholamine transporters that may support volume transmission. These transporters include the equilibrative nucleoside transporters 1, 2, and 4 (ENTs 1,2,4; encoded by *Slc29a1*, *Slc29a2*, and *Slc29a4*, respectively; ENT4 is also referred to as PMAT), the organic cation transporters 1-3 (OCT1-3; encoded by *Slc22a1*, *Slc22a2*, and *Slc22a3*, respectively), and various ABC transporters. Moreover, ECs supply the CNS with blood-derived building blocks to make catecholamines and they express enzymes to metabolise DA and NA ^30,75–77^. However, whether ECs and pericytes have the capacity to modulate cerebral catecholamine levels in vivo is unknown.

Here, we characterised the uptake of the fluorescent monoamine-like substrates IDT307, ASP, FFN102 and FFN270 and found that FFN270–a fluorescent analogue of NA - labels most cortical capillary pericytes and ECs by mechanisms sensitive to carbenoxolone and lopinavir, but not DAT/NET inhibition (Fig.1-6). FFNs have been used to study neuronal activity-evoked NA and DA uptake and release by noradrenergic and dopaminergic axon terminals in the cortex and basal ganglia, respectively^31,38,76,78–80^. In neurons, FFN270 uptake occurs via NET (but not DAT or SERT) and FFN102 uptake via DAT (but not NET)^31,37,38^ after which both FFNs are packaged into synaptic vesicles via VMAT2^31,37,38^. Catecholamine re-uptake via NET and DAT, which are high-affinity, low-capacity transporters, can additionally be mediated by low-affinity, high-capacity transporters such as PMAT, especially when extracellular monoamine concentrations are high.

However, in ECs and pericytes, FFN270 uptake is not modulated by PMAT knockout or by blocking NET and DAT (Fig. 5m, Fig. 6a-b, Supplementary Fig. 6). This is consistent with the lack of NET, DAT and PMAT expression in the cerebral vasculature (Supplementary Fig. 6c-d)^30^. The lopinavir-associated reduction in FFN270 labelling of ECs and pericytes (Fig. 6e) thus likely occurs by a mechanism independent of PMAT inhibition^39^. For capillary ECs but not pericytes, we found that FFN270 uptake was sensitive to carbenoxolone, which blocks gap junctions and pannexins among other targets^81^ (Fig. 6g). Gap junctions between pericytes and ECs are formed through fenestrations in the basement membrane allowing ions and small molecules including monoamines to pass between them^60–62,82,83^. Transfer between pericytes and ECs is one possibility, however, carbenoxolone also blocks pannexin channels, which can mediate the flux of cationic molecules similar in size to FFN270 and NA^84^. Thus, it remains to be tested what carbenoxolone-sensitive uptake and transfer pathways are involved. Furthermore, while blocking ABC efflux did not modulate capillary FFN270 labelling, it amplified arteriole labelling suggesting the presence of distinct efflux and influx pathways in different vascular compartments. Together, these pharmacological experiments highlight the need for more specific genetic manipulations to identify potential mechanisms of FFN270 import, intercellular redistribution, retention, and efflux.

Surprisingly, cortical capillary ECs strongly expressed DDC, which generates DA and NA from levodopa and droxidopa, respectively (Fig. 7a, Supplementary Fig. 8). Administration of droxidopa into the blood raised cortical NA levels sensed by neurons via a mechanism largely dependent on endothelial DDC (Fig. 7b-f). Furthermore, in the presence of a peripheral DDC blocker, droxidopa-treated endothelial *Ddc* knockout mice moved farther than controls (Fig. 7h-i). Droxidopa has previously been shown to reduce hyperactivity in a rodent model of ADHD and improve ADHD symptoms in patients ^27,85^. This raises the possibility that droxidopa could exert at least some of its therapeutic effects through the endothelial DDC-mediated synthesis of NA. While the droxidopa-evoked increase in NA sensed by neurons was relatively subtle (Fig.7c-d), it is possible that most of the NA synthesised remains within ECs where it might be stored or degraded via the enzymes monoamine oxidase and catechol-O-methyltransferase, which are highly expressed by ECs and essential for catecholamine breakdown^29,75–77^.

Aside from neurons, ECs therefore appear uniquely equipped with the machinery to metabolise and transport catecholamines, which raises several questions. First, do ECs act as a catecholamine source or a ‘sink’ clearing excess DA or NA (e.g. via breakdown, storage or release into the blood)? If ECs and pericytes are unable to sequester catecholamines into vesicles, these are likely to accumulate in the cytoplasm, be degraded, or undergo efflux. Notably, while FFN270 labelling of pericytes and ECs was sustained for several hours in vivo, it appeared in a diffuse rather than punctate manner suggesting non-vesicular storage of FFN270 (Fig. 3c). Second, does vascular catecholamine handling modulate neuronal circuits and behaviour, and does this occur in a brain region-specific manner? The physiological function of endothelial DDC remains unknown – while open field locomotion did not differ between untreated control and *Ddc*^fl/fl^ VEC^Cre^ mice (Fig. 7g, Supplementary Fig. 9b-g), other behavioural tests linked to reward, motivation, sociability, sleep and memory remain to be tested. DDC also converts levodopa to DA, 5-hydroxytryptophan to serotonin and aromatic amino acids to trace amines. Blood levels of several of these naturally occurring DDC substrates fluctuate with food intake, time of day, exercise and infection^86–90^ . Whether endothelial DDC acts on these precursors and if this modulates circuit function warrants further investigation. Furthermore, our tracer experiments were conducted in the cortex, which is much more densely innervated by noradrenergic than dopaminergic axons^10,34,91^. Follow-up work could be conducted in a DA-rich region such as the striatum, where LC innervation is sparse compared to cortex^34^. And third, could the vasculature provide a therapeutic target to restore catecholamine levels in a wide range of neurological and psychiatric conditions including PD, ADHD, Huntington’s disease, Tourette syndrome, schizophrenia, autism, depression, addiction and eating disorders? Identification of the enzymes, influx and efflux transporters and connexin gap junctions involved in vascular catecholamine handling may provide therapeutic strategies for these CNS disorders.

Together, the FFN270 and DDC experiments address distinct aspects of vascular monoamine handling: tracer uptake and metabolism of an administered NA precursor, respectively. Whether vascular cells take up endogenous NA, how endothelial-derived NA is released, and when uptake, synthesis or breakdown predominates remains to be tested. One possibility is that vascular cells act as a sink for extracellular catecholamines, whereas intracellular synthesis by DDC may become relevant when blood levels of exogenous precursors such as droxidopa or levodopa rise, as in therapy. Direct measures of endogenous noradrenaline clearance and endothelial-to-parenchyma release will be required to determine whether, and under which conditions, vascular cells alter physiological catecholamine signalling.

## Methods

### Ethics approval and consent to participate

All mouse procedures were performed in accordance with the Boston Children’s Hospital Institutional Animal Care and Use Committee following NIH guidelines for the humane treatment of animals or the UK Home Office regulations (Guidance on the Operation of Animals, Scientific Procedures Act, 1986) and the advice of the UCL Animal Welfare Ethical Review Board. Mouse work was carried out with approval of animal protocols 00002917, 00002118 and PPL 70/8976. For all human work, ethical approval was obtained from the Institutional Review Board (IRB 09-02-0043; secondary use IRB P00056318) and the National Health Service (REC number 12/NW/0568). Informed consent was obtained from all patients or their legally authorized representatives, with child assent from paediatric patients when appropriate.

### Animals

Mice aged P20-322 of either sex were housed under a 12-h light/dark cycle in cages with Aspen chip and Sizzle-Nest bedding or with Biofresh™ Performance Bedding / Pelleted cellulose 1/8. Cages contained a tunnel or Bed-r’Nest shredded paper for environmental enrichment. Mice were housed at 21 ± 1 °C and 45–65% humidity. All mice were fed normal chow and tap water ad libitum. Mice of the same sex were housed in groups of up to five wherever possible. Mice were bred on a C57BL/6 background. The following mice were obtained from JAX: NG2-dsRed mice that have pericytes, SMCs and OPCs labelled with dsRed under the NG2 promotor (JAX Stock No: 007906)^50^; *Cx3cr1*-eGFP mice that have eGFP replacing the *Cx3cr1* gene in microglia and macrophages (JAX Stock No: 005582)^56^. *Pf4*-Cre mice expressing Cre under the macrophage *Pf4* promoter (JAX Stock No: 008535)^57^ crossed with mT/mG mice that have membrane-bound tdTomato (mT) expression (driven by the universal β–actin (ACBT) promotor) be replaced by membrane-bound eGFP (mG) expression in the presence of Cre (JAX Stock No: 007676)^92^; *Tagln*-Cre mice expressing Cre under the smooth muscle *Tagln* promoter (JAX Stock No: 017491)^93^; Ai14 mice with Cre-dependent expression of tdTomato (JAX Stock No: 007914)^48^; Ai3 mice with Cre-dependent expression of EYFP (JAX Stock No: 007903^48^); ^96^*Foxd1*-Cre mice expressing Cre under the pericyte and fibroblast *Foxd1* promotor (JAX Stock No: 012463)^94^ crossed with Ai3 and NG2-dsRed mice to distinguish EYFP-labelled fibroblasts from EYFP and dsRed-labelled pericytes; and *Ddc*^fl/fl^ mice that have loxP sites flanking exon 7 of the *Ddc* gene (JAX Stock No: 036771^95^) crossed to VEC^Cre^ mice expressing Cre under the endothelial *Cdh5* promoter (JAX Stock No: 017968^96^) to knockout *Ddc* in ECs. *Atp13a5*-2A-CreERT2-IRES-tdTomato mice that have tdTomato and tamoxifen-inducible Cre recombinase expressed under the CNS-specific pericyte *Atp13a5* promotor were obtained from Zheng Zhao who generated these mice^49^. *Slc29a4* knockout (KO) mice were obtained from Joanne Wang who generated these mice^59^. *Slco1c1*-CreERT2 BAC mice that have CNS endothelial cells and astrocytes expressing tamoxifen-inducible Cre recombinase were obtained via Chenghua Gu from Markus Schwaninger who generated these mice^47^. *Slco1c1*-CreER Ai14 mice received 100 mg/kg tamoxifen (Sigma, T5648, prepared in corn oil at room temperature with shaking) via oral gavage for 4 consecutive days at least 2 weeks prior to imaging or a single subcutaneous injection of 0.125 mg 4-hydroxytamoxifen (Sigma, H7904, dissolved 1:3 in ethanol:oil, vortexed with a hand warmer immediately prior to injection) into the neck fold at postnatal day 1. Since Cre-mediate recombination in *Slco1c1*-CreER mice occurs in both ECs and astrocytes (e.g. see Fig. 2H in^47^), we performed additional CD31 staining to more reliably identify both cell types in cortical slice experiments using *Slco1c1*-CreER Ai14 mice. Mouse cohorts were not sufficiently powered for meaningful sex-based comparisons.

### AAV production and in vivo delivery

AAV BI30-*Slc6a2* was generated using a plasmid comprised of the mouse NET coding sequence (*Slc6a2*, RefSeq: NM_009209.3) under the control of the universal CAG promoter, followed by WP3E3 and a BGH polyadenylation sequence. The plasmid was cloned and sequence-verified by VectorBuilder (ID: VB251107-1397tcp) and packaged into the BI30 capsid^54^ by the Janelia Viral Tools facility at a titre of 1.82 x 10^13^ vector genomes (vg) per ml. Mice were injected with AAV BI30-*Slc6a2* (r.o., 1.38E13 vg/ml/kg) from ∼P14 for in vivo two-photon imaging experiments 2-3 months later (see below). AAV BI30-CAG-Cre-3xmiR122 (AAV BI30-Cre) was produced at a titre of 2.69 x 10^13^ vg/ml (SignaGen, SL116366). Ai14 mice were injected with AAV BI30-Cre (r.o., 4.17 x 10^12^ vg/kg) at P21 and recombination was assessed at P42. Retro-orbitally injected AAVs were diluted in 80-130 µl of sterile saline prior to injection. AAV9-hSyn-NE2h was produced at a titre of 4.3 x 10^13^ vg/ml (WZ Bioscience) and diluted to 1.4 x 10^13^ vg/ml in PBS prior to stereotaxic injection into the primary somatosensory cortex of *Ddc*^fl/fl^ or *Ddc*^fl/fl^ VEC^Cre^ mice (i.c., 0.5 µl, 2 nL/s using Drummond Nanoject III) immediately before placement of the cranial window (see below).

### Tissue clearing

NG2-dsRed mice were injected retro-orbitally with Alexa Fluor 647-conjugated antibodies against CD31 (0.4 µg/g mouse weight, BioLegend 102516) 10 minutes prior to perfusion with 20 ml of ice-cold PBS, followed by 20 ml of ice-cold 4% PFA. Brains were extracted and fixed at 4°C in 4% PFA overnight. Hemispheres were cut separate and incubated at room temperature for 7-21 days on a shaker in CUBIC reagent 1 (CUBIC-R1) solution containing distilled water with (in weight/volume) 25% urea, 15% Triton X-100 and 25% N,N,N0,N0-Tetrakis(2-hydroxypropyl)-ethylenediamine^97^. Cleared brain tissue was placed on a glass bottom dish (Mattek) containing CUBIC-R1 and cortical z-stacks were acquired using a 10x objective on a Zeiss LSM 880 microscope.

### Acute cortical slice and skull cap imaging

Following cervical dislocation, decapitation and brain extraction, 250-300 µm-thick sagittal brain slices were prepared on a Leica VT1200S vibratome in ice-cold, oxygenated (95% O_2_/5% CO_2_) slicing solution (pH = 7.4, 315 milliosmol) containing (in mM): 0.5 CaCl_2_, 25 glucose, 20 HEPES, 2.5 KCl, 1 kynurenic acid, 10 MgCl_2_, 5 Na-ascorbate, 30 NaHCO_3_, 1.2 NaH_2_PO_4_, 3 Na pyruvate and 93 N-methyl-D-glucamine chloride (NMDG-Cl)^98^. Incubation with tracers and conjugated antibodies was performed at room temperature in oxygenated slicing solution for 30 minutes at the following concentrations: false fluorescent neurotransmitters 270 (FFN270; 100 µM, Tocris Bioscience 6717) and 102 (FFN102, 100 µM, Abcam ab120866), 4-(4-dimethylamino)phenyl-1-methylpyridinium iodide (IDT307; 100 µM, Sigma-Aldrich SML0756), 4-(4-(dimethylamino)-styryl)-N-methylpyridinium iodide (ASP; 100 µM, Biotium 70006), NeuroTrace (1:25, ThermoFisher N21480), lectin (10 ug/ml ThermoFisher, I32450 or L32470), Alexa Fluor 647-conjugated CD31 (1:100, BioLegend 102516) or Alexa Fluor 647-conjugated CD206 (1:50 , BioLegend 141712). Aside from NeuroTrace^53^, TO-PRO-3 labels pericytes in live acute cortical slices and in vivo^99–100^. For pharmacological experiments, slices were pre-incubated in slicing solution with nomifensine (2 µM, Cambridge Bioscience, HY-B1110A), lopinavir (40 µM, Sigma-Aldrich, SML1222) or a cocktail of MK-571 (100 µM, Tocris, 2338) and elacridar (10 µM, Cayman, 18128) for 15 minutes followed by the same solution with FFN270, lectin and Alexa Fluor 647-conjugated CD31 for 30 minutes. Slice incubations with carbenoxolone (500 µM, Cayman, 18240) generated foam during oxygenation and were performed with a minimum incubation volume of 2 ml with the dye co-incubations reduced to 15 minutes. Slices were washed three times in oxygenated slicing solution, secured onto glass bottom dishes (Mattek) or slides containing the same solution and z-stacks were acquired using a Zeiss LSM 700 confocal microscope or a Zeiss LSM 880 microscope with 10x and 20x objectives. The same procedure was followed for dura-containing skull caps, which were trimmed around the edges prior to incubations and imaging. In a subset of mice, hydroxyapatite-binding Osteosense (20 µM in PBS, PerkinElmer NEV10053EX) was administered at 6.3 µl/g intraperitoneally 2 hours prior to slicing to visualise skull bone.

The FFN270 fluorescence was measured in a single plane in the soma of pericytes, endothelial cells, astrocytes, microglia, perivascular macrophages and oligodendrocyte progenitor cells and normalised to that of the FFN270 background fluorescence. Labelled cells were defined by their somata FFN270 fluorescence (F) exceeding 2.5-fold that of the background fluorescence (F_background_), which was measured adjacent to labelled cells over an area similar in size to the labelled cells. Investigators were blinded to all treatment conditions, and the branch order was recorded for as many ECs and PCs as identified. Because FFN270 incubation times were halved for slices treated with carbenoxolone or its vehicle (see above), only the top 10 most brightly labelled ECs or PCs were quantified (in 3-4 stacks, results are shown as averages per mouse).

### Immunohistochemistry and RNAscope

Following imaging of FFN270 and CD31-labelled vessels in live acute cortical slices from NG2-dsRed *Foxd1*-Cre Ai3 mice, we fixed slices, stained EC nuclei for ETS-related gene (ERG)^51,52^ and re-imaged the same vessels. While ERG is expressed by both ECs and pericytes on a mRNA level^30^, we found that ERG was expressed in ECs and not pericytes or fibroblasts on a protein level (Supplementary Fig. 1f). Slices were fixed for 1 hour in 4% PFA, blocked for 2-3 hours at room temp in blocking buffer (containing 10% (v/v) horse serum, 0.3% (v/v) Triton X-100, 1.5% (w/v) glycine and 1% (w/v) BSA in PBS^102^) and incubated in the same solution at 4°C overnight using an anti-ERG antibody (1:250, Abcam, ab92513). Following four 10-minute washes in PBS, slices were incubated with an anti-rabbit DyLight™ 755 antibody (Thermo Fisher Scientific, SA5-10043) in blocking buffer at room temperature for 2-3 hours. Slices were washed in PBS and mounted using ProLong™ Diamond Antifade Mountant (Thermo Fisher Scientific, P36970). The same procedure was followed for human cortical tissue stained for ERG using an anti-rabbit DyLight™ 755 or an anti-rabbit Alexa Fluor 555 antibody (Thermo Fisher Scientific, A32794). In mice, the FFN270 fluorescence was quantified in a single plane in the somata of ERG (+) FOXD1 (-) NG2 (-) ECs or ERG (-) FOXD1 (+) NG2 (+) pericytes from images obtained from live acute cortical slice imaging once the identity of these cells was confirmed by re-aligning these images with images acquired from the same vessels following fixation and ERG staining (Fig. 2e, Supplementary Fig.1c-e). In human, FFN270 imaging was performed following live FFN270 incubations either in live tissue or immediately 1 hour after tissue fixation after which ERG staining was used to confirm the identity of the cells imaged. In control experiments, we repeated FFN270 fluorescence measures at the time of ERG labelling (Supplementary Fig. 5b). For DDC protein staining, mice were anesthetised using avertin (∼700 mg/kg, i.p., prepared fresh from a 40 mg/ml PBS stock) and cardiac perfused with ice-cold 20 ml PBS followed by 20 ml 4% PFA after which brains were extracted for overnight fixation in 4% PFA at 4°C. Following 3 washes in PBS, brains were placed in 30% sucrose in PBS (w/v) for at least 24 hours, transferred into a 2:1 solution of O.C.T (Tissue-Tek) and sucrose (30% w/v in PBS) for 45 min before freezing on dry ice and storage at −80°C. Brains were then sliced into 50 µm sections on a cryostat. Slices were blocked and washed as above and stained using antibodies against DDC (1:500, Abcam, ab3905; or R&D Systems, AF3564-SP) and CD31 (1:100, R&D Systems, AF3628). A similar procedure was followed for mouse cortical tissue stained for CD13 (1:100, R&D Systems, AF2335) except that i) after overnight fixation, brains were sliced at 50-100 µm at room temperature on a vibratome, and ii) the CD13 antibody incubation was 48 hours. The following secondary antibodies were used (1:500): anti-goat Alexa Fluor Plus 647 (A32849), anti-rabbit Alexa Fluor Plus 555 (A32794) and anti-rabbit Alexa Fluor Plus 488 (A32790). For the DDC antibody from Abcam, antigen retrieval (80°C for 20 min in PBS with 10 mM tri-sodium citrate at pH 8.2) was performed prior to blocking. The specificity of DDC antibodies was validated using *Ddc* knockout mice (Supplementary Fig. 8c-e). RNAscope was performed using RNAscope™ Probes - Mm-*Ddc* (ACD, Cat No. 318681) and Mm-*Slc29a4*-C2 (ACD, Cat No. 459531-C2, targeting nucleotides 175 – 1154 corresponding to part of exon 1, all of exons 2-7 and most of exon 8 of *Slc29a4*). Slices 15 µm thick were prepared using a cryostat (as for DDC protein staining), processed as per the manufacturer’s instructions and counterstained with DAPI, CD31 and ERG antibodies as described above. For slices from NG2-dsRed mice, the dsRed signal was amplified using an anti-RFP antibody. Mean *Slc29a4* fluorescence was quantified in blood vessel or choroid plexus (CP)-associated somata in FIJI. In confocal images of the somatosensory cortex, DAPI and CD31 channels were binarized, and a region was created encircling each binarized DAPI-labelled nucleus. After enlarging the parameter of each region by 1 µm, the regions were overlayed with the binarized CD31 channel and regions within or outside CD31-labelled vessels were selected and overlayed with the raw *Slc29a4* channel to measure the mean *Slc29a4* fluorescence in vascular-associated or non-vascular cells, respectively. The total *Slc29a4* signal for each cell was obtained by multiplying mean fluorescence by region area. Total *Slc29a4* signal in vascular-associated cells was then divided by total signal in non-vascular cells and expressed as F_vascular_/F_non-vascular_. To measure the *Slc29a4* fluorescence in CP cells, images were cropped to include only the CP or only the brain regions surrounding the ventricle. For the latter, the *Slc29a4* fluorescence was quantified from non-vascular cells as described above, whereas for the CP, it was measured in all nuclei and then divided by the signal in non-vascular cells (F_CP_/F_non-vascular_) as above. In *Slc29a4* KO mice, which have exons 3-7 removed^59^ (leaving only ∼285 nucleotides of the probe target region intact), the *Slc29a4* signal strength was significantly reduced in CP cells compared to WT mice (Supplementary Fig. 6c-d).

### In vivo two-photon imaging

All mice on anaesthesia had their body temperature maintained at 36–37 °C and eyes protected from drying with polyacrylic acid eye drops. For craniotomies performed under terminal anesthesia^102^, mice were anesthetised using urethane (1.55 g kg^−1^ in two doses 15 min apart; Sigma-Aldrich, 94300) and mechanically ventilated using medical air supplemented with oxygen using a MiniVent (model 845). Following skull exposure, a custom-built headplate (centred 3 mm laterally from the midline and immediately caudal to the coronal suture) was attached using superglue gel to head-fix mice to a custom-built stage. A drill was used to perform a craniotomy of ∼2 mm in diameter. The dura was removed and the exposed cortex was submerged for 30 minutes with HEPES-based artificial cerebrospinal fluid (aCSF) containing FFN270 (100 µM) and (in mM): 140 NaCl, 10 HEPES, 2.5 KCl, 1 NaH_2_PO_4_, 10 glucose, 2 CaCl_2_, 1 MgCl_2_ (pH 7.4). In a subset of experiments, FFN270 was co-incubated with Sulforhodamine 101 (SR101, 25 µM; Molecular Probes, S359) to label astrocytes. FFN270 (and where applicable SR101) - containing aCSF was removed and replaced with the same solution without FFN270 (and where applicable SR101) prior to applying aCSF with 2% agarose (33-37°C) and placing a glass coverslip to cover the agarose aCSF. To image FFN270 uptake by pericytes in real-time, in a subset of experiments (Fig. 3d) FFN270 was applied to the exposed barrel cortex during in vivo two-photon imaging. Two photon imaging was performed in cortical layers I-III using a Newport / Spectra-Physics Ti:Sapphire Mai Tai laser pulsing at 80 MHz and a Zeiss LSM 710 microscope with a 20x water immersion objective (numerical aperture 1.0) and ZEISS ZEN 2011 software. Fluorescence was evoked using a wavelength of 760 nm for FFN270, 940 nm for SR101 and 940 nm or 1000 nm for dsRed. After z-stacks were maximum intensity projected and co-registered using the StackReg plugin in FIJI, the FFN270 fluorescence in the somata of pericytes, neurons, astrocytes or presumed LC axon varicosities was normalised to that of the FFN270 background fluorescence. Labelled cells were defined by their somata FFN270 fluorescence (F) exceeding 2.5-fold that of the background fluorescence (F_background_).

For mice recovering from craniotomy surgeries, mice were anesthetised with isoflurane, injected subcutaneously with the analgesic Ethiqa XR (3.25 mg/kg) and a craniotomy 3-4 mm in diameter was performed over the right primary somatosensory cortex. For experiments in Fig.7c-e, mice were stereotaxically injected i.c. with AAV-hsyn-NE2h in the centre of the craniotomy (see above). The skull bone was replaced using a stack of two 3-mm coverslips on top of one 5-mm coverslip placed on top of the intact dura. The coverslips and a custom-made titanium headplate were secured to the skull using cement (C&B Metabond, Parkell) and mice were placed in a heated cage until they fully regained mobility before being returned to their home cage for two weeks to recover from surgery. Mice were head-fixed on a custom-built running-wheel prior to awake in vivo two-photon imaging in layers I-III using an Olympus FVMPE-RS microscope with a 25x water immersion objective (NA 1.0) and Olympus FV31S-SW FluoView. For Fig. 3a-b,h-i, following a baseline recording (z-stacks acquired every 1.5 minutes), mice were transiently anesthesised with isoflurane for a r.o. injection of FFN270 (15 mg/kg in saline) and imaging was resumed in awake mice thereafter. For Fig. 3g,k-l, mice were injected with nomifensine (20 mg/kg, i.p.) or its vehicle ∼1 hour before recording the baseline. FFN270 was prepared from a 50 mM stock dissolved in DMSO and diluted in sterile saline with the DMSO dose and total injection volume per mouse not exceeding 1.17 ml/kg and 180 µl, respectively.

For Fig. 7c-e, mice were injected with Texas Red (r.o., ∼0.3 mg in 50-100 µl saline, D1830, Invitrogen, under 3% isoflurane) and allowed to recover from anaesthesia prior to a baseline recording of hsyn-NE2h. Mice were then re-induced with isoflurane and injected with droxidopa (r.o., 50 mg/kg, Cayman, 23779) prior to continued awake imaging 5 min later. Image stacks were acquired every 2 min. The droxidopa stock was always prepared freshly immediately prior to imaging by dissolving 4 mg/ml in saline supplemented with 0.01% (w/v) ascorbic acid using heated vortexing for 5-10 min (followed by cooling to room temperature).

Fluorescence was evoked using a wavelength of 820 nm for FFN270 and 940 nm for tdTomato, Texas Red and hsyn-NE2h.

### Cortical noradrenaline measures by LC-MS/MS

*Ddc*^fl/fl^ control or *Ddc*^fl/fl^ VEC^Cre^ mice were briefly anaesthetised with 3% isolflurane and injected with droxidopa (r.o., 50 mg/kg, Slate Pharmaceuticals, NDC 70436-142-06) before being returned to their cage. At 20 min post-injection, mice were anasthesised with avertin (i.p.) for a cardiac perfusion at 9 ml/min with ice-cold 20 ml PBS, after which cortices were immediately extracted, weighed and frozen using liquid nitrogen and stored at −80°C. The droxidopa stock (4 mg/ml) was prepared immediately prior to the treatment of mice using heated vortexing for 5-10 min (followed by cooling to room temperature). Cortical tissue was homogenised in 85% acetonitrile containing the stable-isotope internal standard NA-d6 (100 nM), centrifuged for 15 min at −9°C and supernatants were dried under nitrogen. Samples were derivatised using dansyl chloride in sodium carbonate buffer (0.1M, pH = 11) for 30 min at 37 C° in the dark, quenched with formic acid and centrifuged for 10 min before transfer to micro inserts in amber autosampler vials. NA levels were quantified by LC-MS/MS using an AB Sciex 7500 triple quadrupole mass spectrometer coupled to an Agilent 1290 LC system and a Phenomenex Kinetex Polar C18 column. Data were acquired in positive electrospray-ionisation mode using multiple-reaction monitoring with transitions of m/z 869.5 to 170 and 869.5 to 303.1 for NA and m/z 875.5 to 170 and 875.5 to 308 for NA-d6. NA concentrations were quantified from a 1:3 serially diluted external standard curve. NA concentrations were first normalized to the cortical wet weight, after which each value was normalized to the mean of the ctrl values as shown in Fig. 7f.

### Open field exploration

Mice were placed into an arena (28 x 26.8 x 20.4 cm; L x W x H) in a sound-proof chamber and allowed to move freely for 15 or 60 min. The arena was illuminated with a LED set to 0.5 lux measured in the centre of the arena floor. The movement of mice was recorded using the integrated PhenoTyper video acquisition system (Noldus Information Technology) at 30 Hz, 704 x 480 pixel resolution, and movement traced using Ethovision XT (Noldus, version 17) software to quantify cumulative distance travelled calculated from tracing the centre-point of mouse bodies. Centre entries and centre times were quantified from mice entering a ∼ 15 x 15 cm centre zone in the centre of the arena. To determine distance moved and time spent as a function of distance from arena centre, the arena was divided into a 12 x 12 grid (2.23 x 2.33 cm each) and for each grid radial distance measures were obtained by calculating the Euclidean distance between its centre and the arena centre. Grids were binned into radial distances at 2 cm increments and movement and time spent normalised to number of grids in each bin (Supplementary Fig. 9e-g). Mice were injected with carbidopa (i.p., 25 mg/kg, Cayman, 23783) 20 min before droxidopa (i.p., 50 mg/kg, Cayman, 23779) and placed in the middle of the arena immediately after droxidopa injection. The droxidopa stock was always prepared freshly immediately prior to imaging by dissolving 4 mg/ml in saline supplemented with 0.01% (w/v) ascorbic acid using heated vortexing for 5-10 min (followed by cooling to room temperature). All *Ddc*^fl/fl^ VEC^Cre^ were littermates of their *Ddc*^fl/fl^ controls and therefore matched for age, sex, time of droxidopa treatment and batch of droxidopa. Experiments were performed in the first 4 hours of the mouse dark cycle.

### Human tissue

Live human cortical tissue, which was removed as part of a neurosurgical resection from glioma or epilepsy patients, was obtained from 15 patients - three male glioma patients (17, 28 and 65 years old) and five male (4 months old, 2, 3, 6 and 8 years old) and seven female (6 and 13 months old, 8, 10, 13, 14 and 22 years old) epilepsy patients. Tissue was resected from a site distal to the seizure focus or glioma to gain access to underlying ‘diseased’ tissue. Tissue was obtained from Boston Children’s Hospital or the National Hospital for Neurology and Neurosurgery, Queen Square, London. Tissue was transported to the lab in transport solution: oxygenated ice-cold slicing solution, HEPES-based aCSF or transfer solution containing (in mM): 80 NaCl, 75 sucrose, 2.5 KCl, 1.25 NaH_2_PO_4_, 26 NaHCO_3_, 10 D-glucose, 0.5 CaCl_2_, 7 MgCl_2_, 1.3 Na-ascorbate, 3 Na-pyruvate, supplemented with 100U/ml penicillin-streptomycin and 3 U/ml nystatin. Upon arrival to the lab (typically within 10-20 minutes), all slices were transferred to slicing solution. Tissue was incubated for 1 hour in oxygenated (95% O_2_/5% CO_2_) aCSF containing FFN270 (100 µM), lectin (5-10 ug/ml ThermoFisher, I32450) and Alexa Fluor 594 or 647-conjugated anti-human CD31 (1:100, BioLegend, 303126 or 303111, respectively). For nomifensine experiments, tissue was incubated for 1 hour in aCSF in the absence or presence of nomifensine (2 µM, Cambridge Bioscience, HY-B1110A), followed by 1 hour in FFN270, lectin and Alexa Fluor 594 or 647-conjugated anti-human CD31 in the absence or continuous presence of nomifensine. Tissue was fixed for 1 hour at room temperature, mounted and confocal imaged immediately. In a subset of 4 patients, we live imaged tissue immediately after FFN270 incubations, which revealed similar EC and PC labelling as compared to tissue live incubated with FFN270 and transiently fixed prior to imaging (Fig.5k, Supplementary Fig. 5a). Sex-stratified human data are shown in Supplementary Fig. 5e. All experiments were performed with informed consent and approval from the Boston Children’s Hospital Institutional Biosafety Committee (IBC protocol number 09-102) and the Institutional Review Board (IRB number: 09-02-0043, “phenotyping and banking core of neurological disorders”).

### Statistics and Reproducibility

Statistical tests were performed in GraphPad Prism 10. All graphs show the mean ± standard error of the mean. For pharmacological and *Ddc* or *Slc29a4* knockout experiments, investigators were blinded to the drug treatment or genotype during analysis. Data normality was determined using a D’Agostino & Pearson omnibus test. For normally distributed data comparing two groups, we performed a homoscedastic (equal variance) unpaired Student’s T-test or a heteroscedastic (unequal variance) unpaired Student’s T-test with Welch’s correction. For data comparing three groups, a one-way ANOVA with a Dunnett’s multiple comparison test (to correct for multiple comparison) was performed. To quantify changes in FFN270 fluorescence as a function of capillary branching order in Fig. 3e (right graph) or EC-PC distance in Supplementary Fig. 7a, we assessed whether the slope of the linear regression fit of the data was significantly non-zero. All pairwise and multiple-comparison tests were two-tailed and p values below 0.05 were considered significant. All experiments were independently repeated at least twice.

## Data availability

Source data are provided with this paper. The raw data is available upon request from the corresponding authors and could not be deposited in public general-purpose repositories as its size (approximately 1.4 TB) exceeds their storage limits. There are no restrictions on who the data is made available to or for which purpose it is used for provided the source is appropriately cited. The expected timeframe for response to access is 3-4 weeks. Once access has been granted, the data will be available for download for 3 weeks after which it will be deleted. Once downloaded, the data can be used without any time restrictions. There are restrictions on the data size that can be made available at a given time (approximately 20 GB) unless the requester provides access to a repository with larger storage capacity.

## Acknowledgements

We thank the IDDRC Animal Behavior and Physiology Core and Helena Barr for her comments on the manuscript.

## Authors’ contributions

Concept and design: NK, BS. Acquisition of data: NK, EK, MC, HS, RH, RG, EDB. Analysis and interpretation of data: NK, EK, MC, BS, DA. Supervision: NK, BS, DA. Provision of human tissue: HS, RH, RG, EDB. Writing manuscript: NK. Review and editing: NK, BS, DA, EK, HS, EDB, RG.

