## Supplementary Figures for "Cerebrovascular transport of monoamine tracers and regulation of droxidopa-evoked noradrenaline signalling by endothelial dopa decarboxylase"

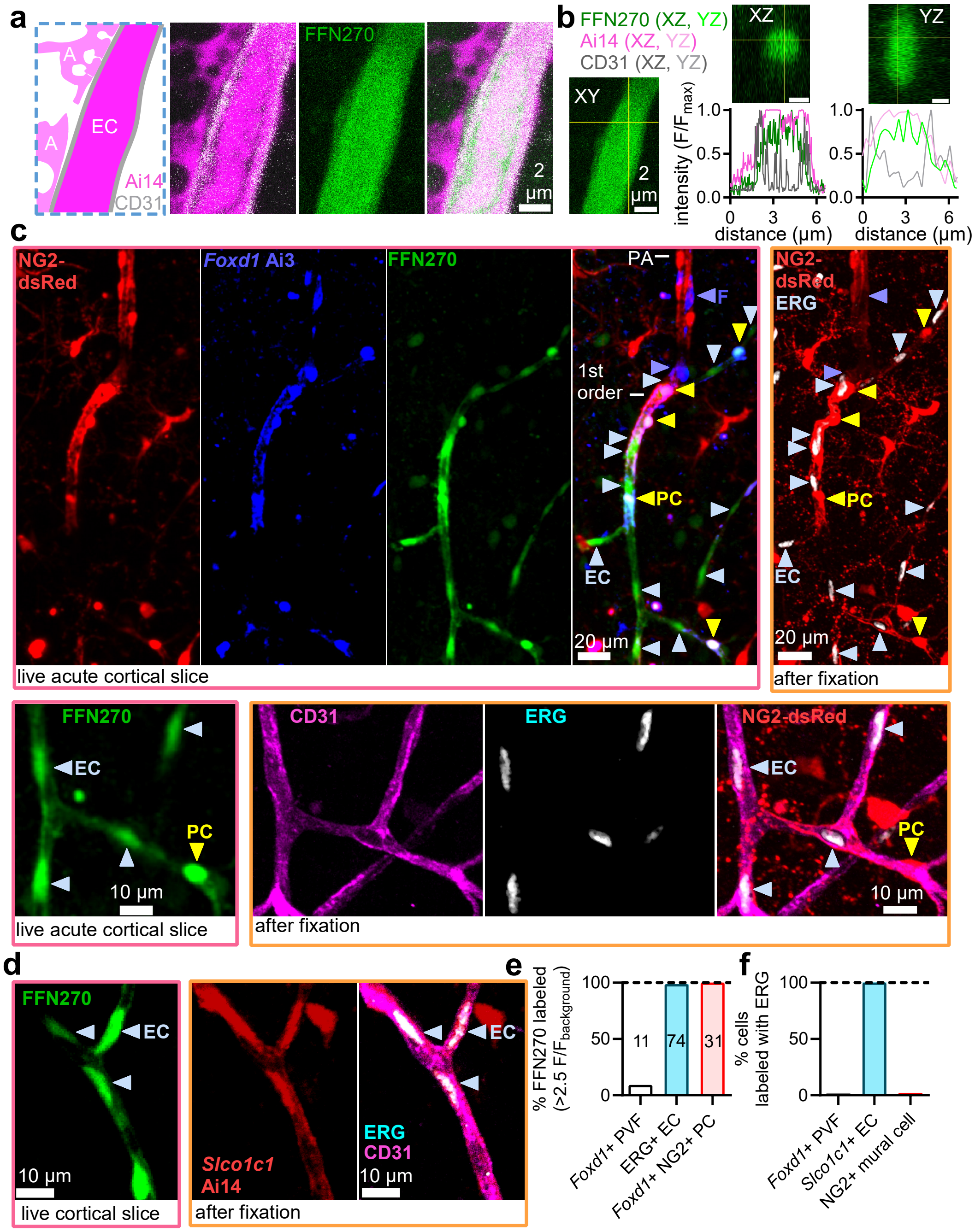


**Supplementary Figure 1: FFN270 enters ECs and colocalizes with ERG-expressing ECs in mouse cortex. a** FFN270-filled EC labelled with tdTomato and outlined by CD31 in a live acute cortical slice from a *Slco1c1* Ai14 mouse. Left schematic shows where astrocyte endfeet (A) and EC are labelled by tdTomato in

*Slco1c1* Ai14 mouse. **b** XY, XZ and YZ views of EC in (a). Fluorescent profiles of FFN270, *Slco1c1* Ai14 and CD31 plotted in bar graphs as described in Fig.1d. **c** FFN270 labels ERG (-) NG2 (+) FOXD1 (+) PCs (yellow arrows) and ERG (+) NG2 (-) FOXD1 (-) ECs (lighter blue arrows) in NG2-dsRed *Foxd1*-Cre Ai3 mouse. ERG (-) NG2 (-) FOXD1 (+) fibroblasts (blue arrows) along arteriole do not colocalize with FFN270. Acute cortical slice was first imaged when alive (images outline by pink box), then fixed and stained for ERG and dsRed and re-imaged to visualise ECs (image outlined by orange box). Bottom panel is a zoom-in of the top panel with ECs labelled using antibodies against CD31 and ERG. Representative image from a male P25 NG2-dsRed *Foxd1*-Cre Ai3 mouse. **d** FFN270 labels ERG (+) *Slco1c1* (+) ECs (lighter blue arrows) in *Slco1c1* Ai14 mouse. **e** Quantification of FFN270 fluorescence from images such as in (c) in PCs, ECs and perivascular fibroblasts (PVFs). Of the 11 PVFs quantified, 5 were found on PAs and 6 on AVs. From 2 male and 2 female NG2-dsRed *Foxd1*-Cre Ai3 mice. **f** ERG specifically labels ECs and not mural cells or PVFs. Quantification included 206 ERG-labelled cells from 3 male and 1 female P20-P200 NG2-dsRed *Foxd1*-Cre Ai3 and *Slco1c1* Ai14 mice. Cells were defined as labelled when the *Foxd1*-Cre Ai3 EYFP, NG2-dsRed or *Slco1c1* Ai14 tdTomato fluorescence in ERG-labelled cells exceeded 2.5-fold that of $F_{background}$. Branch order and number of vessels quantified: 20 PAs, 47 $1^{st}$-$4^{th}$ order capillaries from PA (11x$1^{st}$, 12x$2^{nd}$, 10x$3^{rd}$ and 14x$4^{th}$ order), 37 venules and 102 $1^{st}$-4 order capillaries from AV (26x$1^{st}$, 35x$2^{nd}$, 26x$3^{rd}$ and 15x$4^{th}$ order). Source data are provided as a Source Data file.

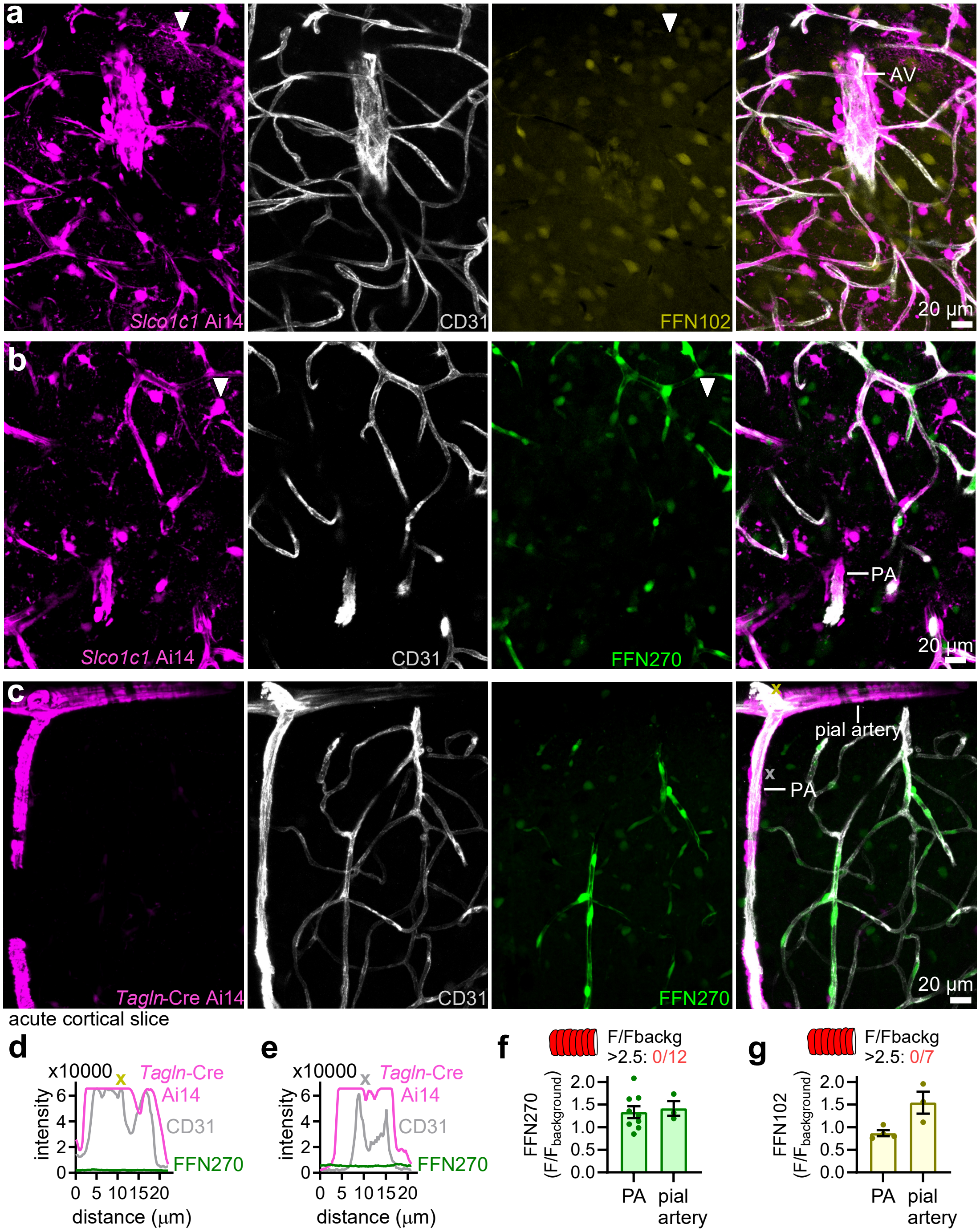


**Supplementary Figure 2: FFN102 and FFN270 are largely absent in *Slco1c1*-expressing astrocytes and *Tagln*-expressing pial artery and penetrating arteriole (PA) smooth muscle cells in live mouse cortical slices. a** Astrocytes (example indicated by white arrow) are not labelled by FFN102 in acute cortical slices from *Slco1c1* Ai14 mice (representative image from 1 male and 2 female P27 mice). No labelling is detected in endothelial cells of ascending venule (AV) and its capillary branches. **b** Astrocytes (example indicated by white arrow) are not labelled by FFN270 in acute cortical slices from *Slco1c1* Ai14 mice (representative image from 1 male and 2 female P27 mice). FFN270 labels capillary endothelial cells and pericytes, but not PA. **c-e** *Tagln*-expressing smooth muscle cells of pial arteries and PAs largely lack FFN270 labelling in acute cortical slices from *Tagln*-Cre Ai14 mice. (d-e) FFN270, Ai14 and CD31 fluorescent line profiles across the pial artery (c) and PA (d) in (c) at the grey and orange crosses indicated, quantified as described in Fig.1d. **f-g** FFN270 (f) and FFN102 (g) fluorescence in PA and pial artery smooth muscle cells. From 2 male P38 *Tagln*-Cre Ai14 mice. Error bars show +/- SEM. Source data are provided as a Source Data file.

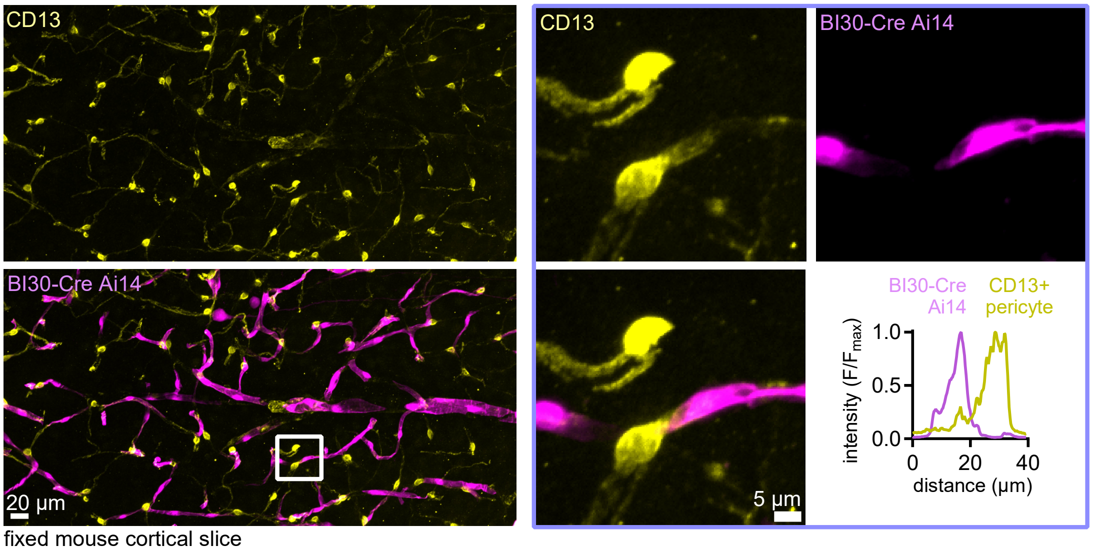


**Supplementary Figure 3: The CNS endothelial-targeting AAV-BI30 capsid[1] does not transduce cortical capillary pericytes.** AAV-BI30-Cre was injected retro-orbitally into P21 Ai14 mice that have cells expressing tdTomato in a cre-dependent manner[2]. Mice were perfusion fixed at P42 to assess tdTomato co-localisation with cortical CD13-stained pericytes. (Right) Zoom-in on pericytes with CD13-tdTomato colocalization quantified as described in Fig. 1d. Source data are provided as a Source Data file.

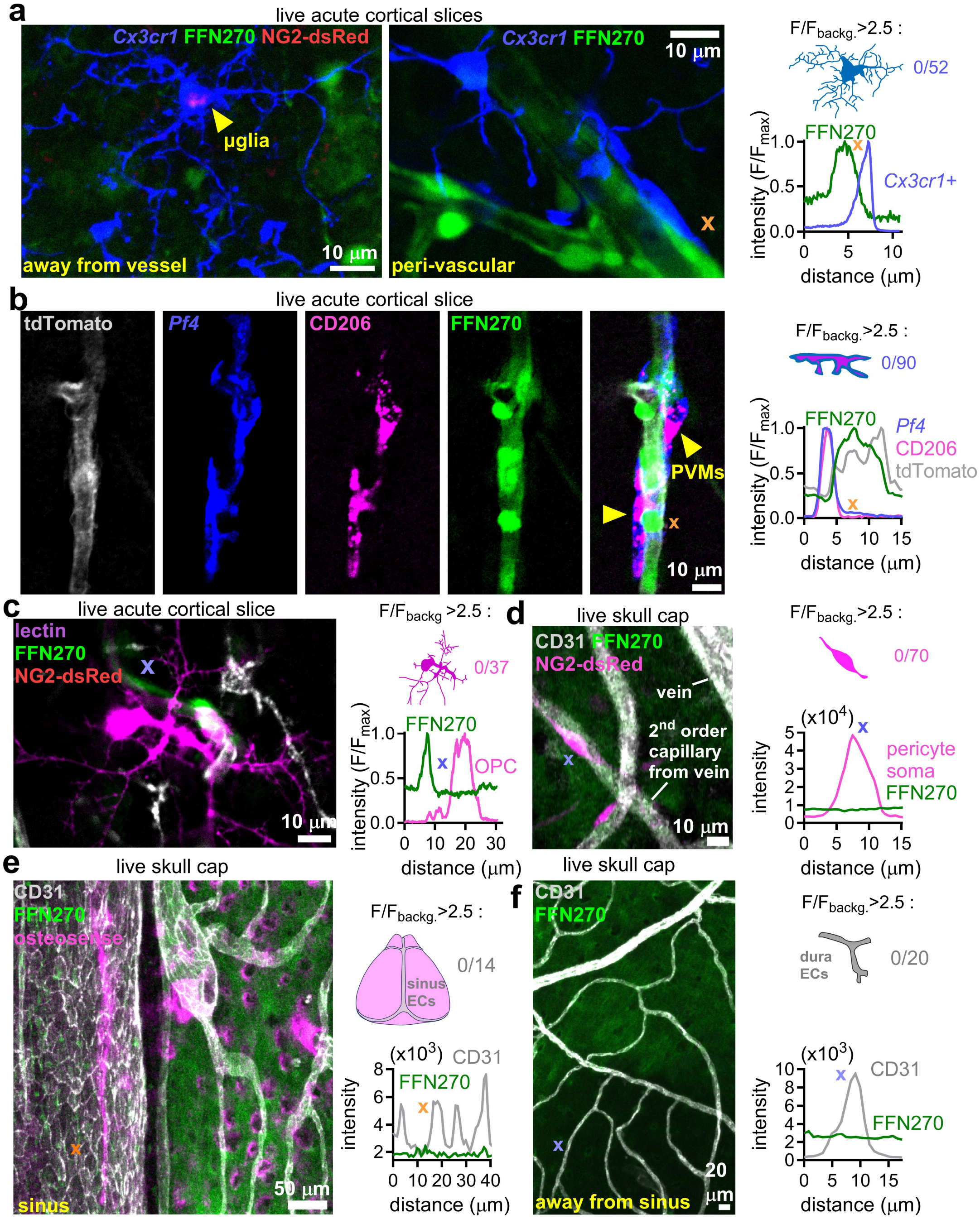


**Supplementary Figure 4: FFN270 does not label microglia, perivascular macrophages, OPCs or the vasculature of the dura mater. a** Microglia away and adjacent to vessels do not co-localise with FFN270 in acute cortical slices from *Cx3cr1*-eGFP mice. The orange cross indicates where the FFN270 and *Cx3cr1*-eGFP intensity profiles were plotted as described in Fig.1d. From 3 female P210-322 *Cx3cr1*-eGFP mice. **b** Perivascular macrophages (PVMs), labelled with eGFP in *Pf4*-Cre x mT/mG mice and co-labelled with a conjugated antibody against CD206, do not co-localise with FFN270. From 3 male P40-41 *Pf4*-Cre x mT/mG mice. **c** OPCs do not co-localise with FFN270 in acute cortical slice from 3 female P31-P210 NG2-DsRed mice. **d** FFN270 does not label capillary pericytes in the dura of live acutely isolated skull caps from 2 male and 1 female P40-250 NG2-dsRed mice. **e** FFN270 does not co-localise with CD31-labelled dura sinus endothelial cells (ECs) in live acute isolated skull caps. Bone is labelled using osteosense (see Methods). Graph shows that FFN270 does not fill the CD31-outlined space filled by EC somata. Notably, FFN270 labelled a small number of cells adjacent to ECs. $F/_{Fbackg.}$ was quantified in 14 transverse or superior sagittal sinuses. **f** FFN270 does not label dura capillary, arteriole or venule ECs. Data in e and f was obtained from 9-11 male and 1 female P38-142 mice (pooled from various genotypes used in this study). Source data are provided as a Source Data file.

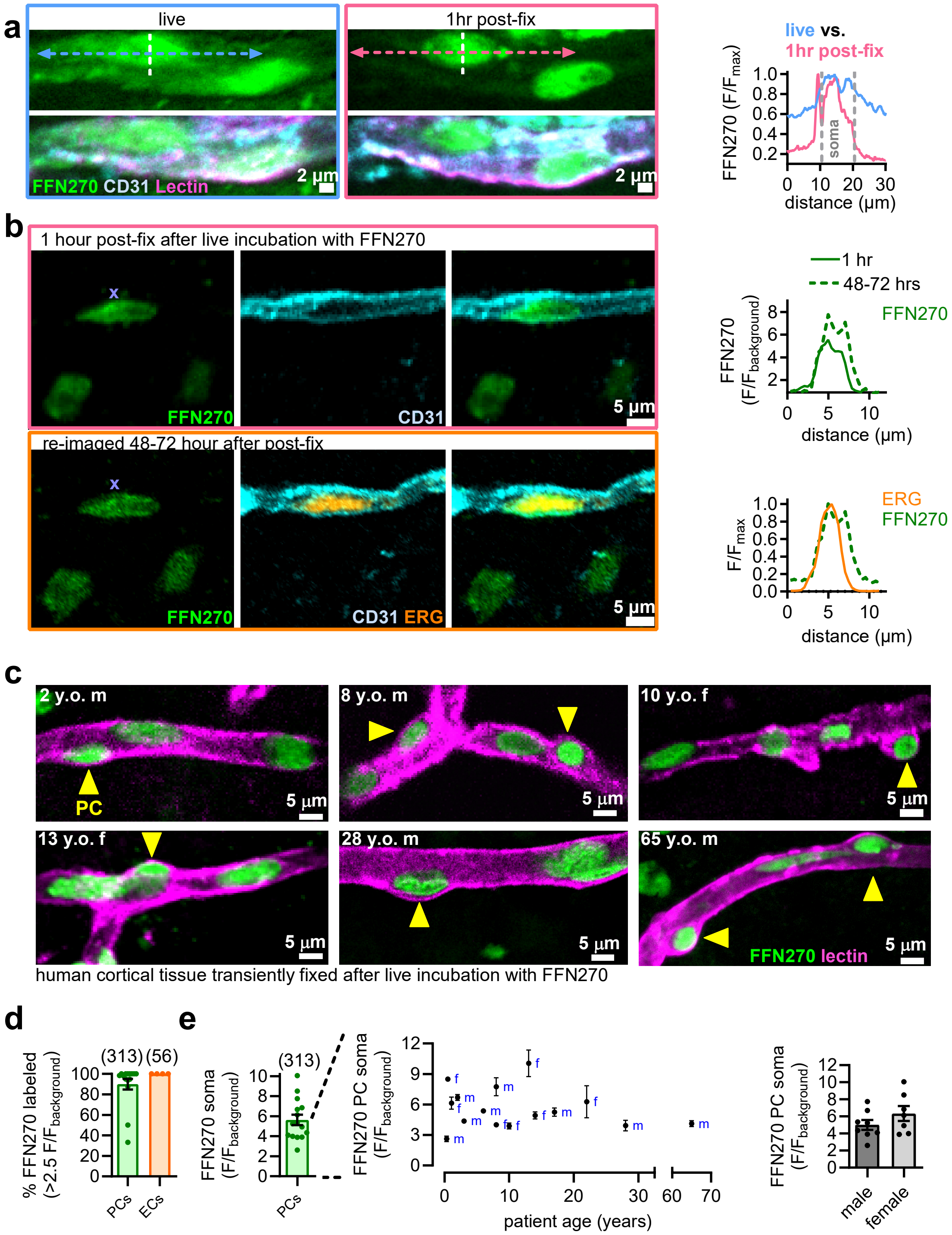


**Supplementary Figure 5: FFN270 labels capillary endothelial cells and pericytes in human cortical tissue. a** Lectin and CD31-labeled capillary in human cortical tissue imaged when alive (blue box) and re-imaged 1 hour after fixation (pink box). FFN270 fluorescence was quantified from the centre of soma (white dashed line) along the length of capillary as described in Fig. 1d. **b** FFN270-labeled EC incubated with FFN270 when alive, imaged after 1 hour fixation (top pink box) and imaged again 48-72 hours following staining for ERG (orange box). Right graphs show FFN270 fluorescence in EC soma normalised as described in Fig.1d. **c** Lectin-labelled capillary PCs (yellow arrows) live incubated with FFN270 prior to fixation and imaging in cortical tissue from 2, 8, 10, 13, 28 and 65 year old (y.o.) male (m) or female (f) patients. **d** Percentage of PCs or ECs labelled with FFN270. Points show the mean of each patient with a total of 313 PCs and 56 ECs included in the analysis. **e** Left bar graph shows the mean normalised FFN270 fluorescence in PCs for all 15 patients with the mean for each patient plotted against age in the middle xy graph, and the right bar graph comparing the mean between male and female patients. Error bars show +/- SEM. Source data are provided as a Source Data file.

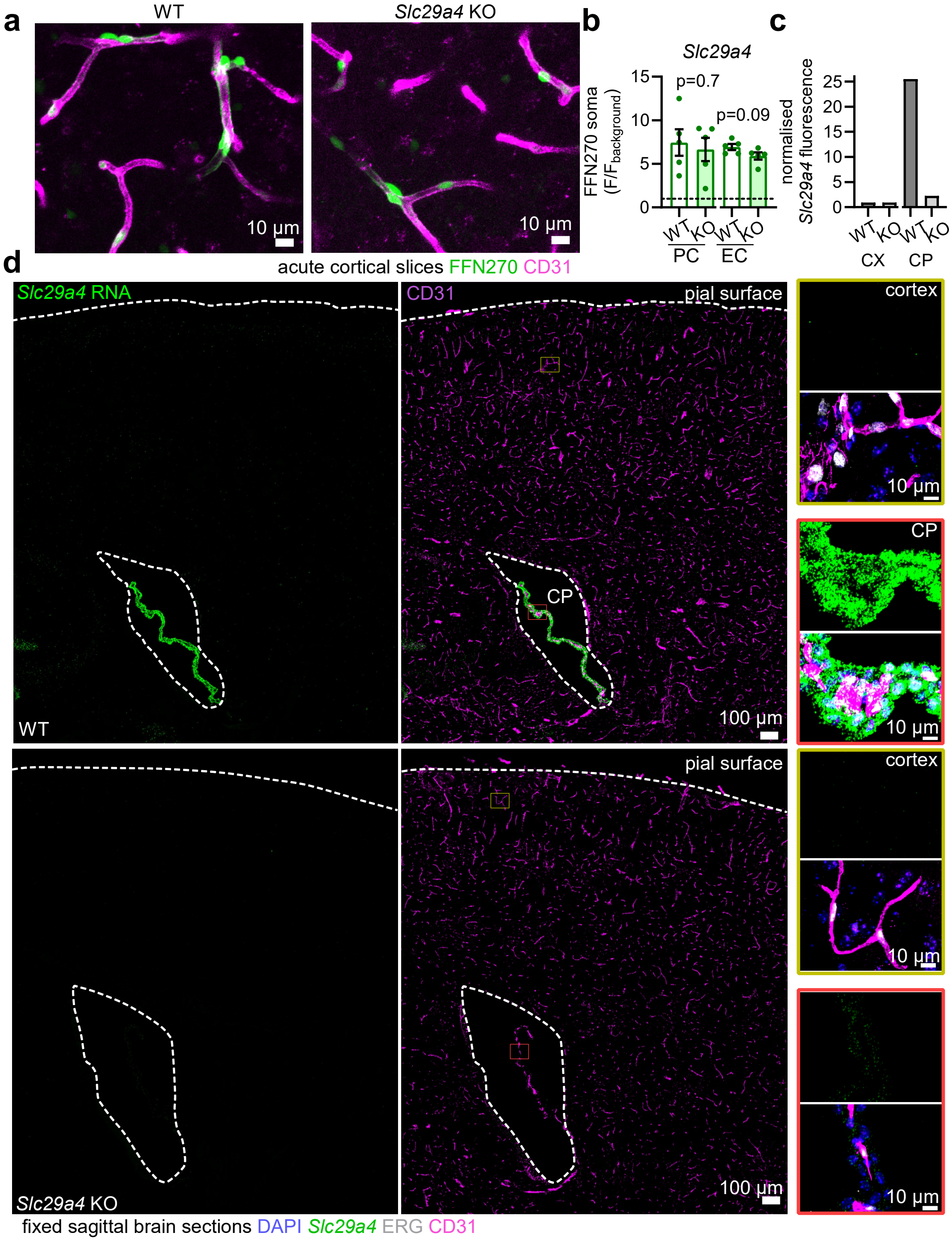


**Supplementary Figure 6: FFN270 uptake by capillary pericytes and endothelial cells occurs by a mechanism independent of the plasma monoamine transporter (PMAT, encoded by *Slc29a4*). a** FFN270 labels capillary ECs and pericytes (PCs) in live cortical slices from *Slc29a4* knockout (KO) mice and age-matched wild-type (WT) littermate controls. **b** FFN270 uptake by ECs or PCs does not differ between WT and *Slc29a4* KO mice. From 1 female and 4 male P30-P75 WT and 1 female and 4 male P30-P75 *Slc29a4* KO mice. P value: unpaired t-tests. **c** *Slc29a4* is expressed in the choroid plexus (CP) and not the vasculature of the mouse somatosensory cortex as quantified from images such as in (d). From 2 male and 1 female P39 WT and 3 female P39 *Slc29a4* KO mice. **d** RNAscope for *Slc29a4* in sagittal brain section from WT and *Slc29a4* KO mice. The pial surface and ventricle are outline by striped lines, and the yellow and red boxes outline zoom-in images of the cortex and CP. Error bars show +/- SEM. Source data are provided as a Source Data file.

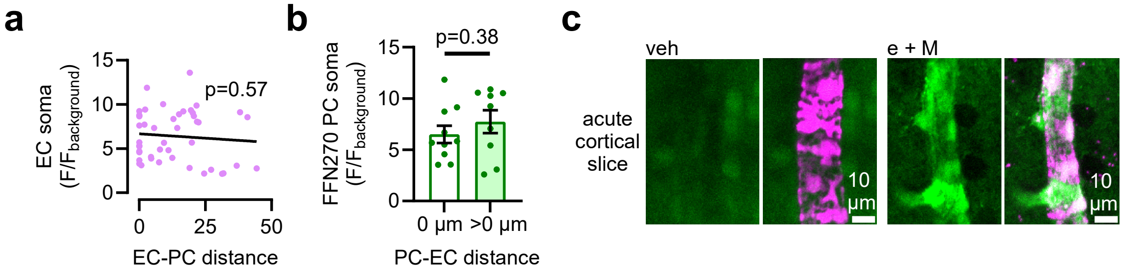


**Supplementary Figure 7: Mechanisms of vascular FFN270 labelling in acute cortical mouse slices from NG2-dsRed mice. a-b** FFN270 labelling of ECs (a) and PCs (b) occurs independent of their somata distances from one another. The closest EC-PC and PC-EC somata distance was quantified post-fixation by measuring the distance between the edges of ERG-labelled ECs to NG2-dsRed labelled PC somata following quantification of their FFN270 fluorescence in live mouse cortical slices from images such as shown in Supplementary Fig. 1c. P values: (a) linear regression, (b) unpaired t test. Points are technical replicates from 2 male and 1 female P20-P25 NG2-dsRed *Foxd1*-Cre Ai3 mice. **c** Blocking ABC efflux transporters with elacridar and MK-571 (e+M) amplifies FFN270 labelling of arterioles as quantified in Fig. 6j. Error bars show +/- SEM. Source data are provided as a Source Data file.

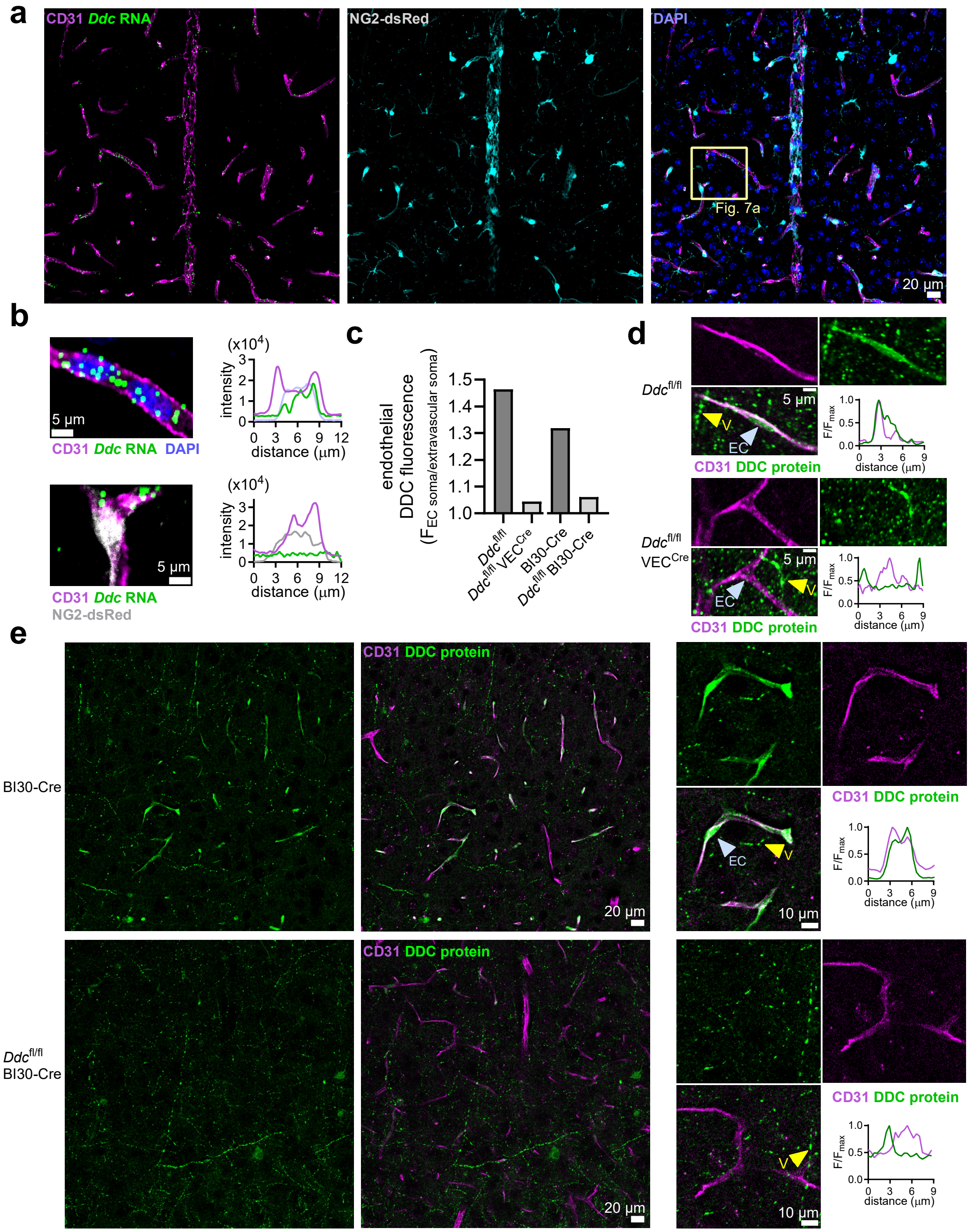


**Supplementary Figure 8: RNAscope and immunohistochemistry in ctrl and *Ddc* knockout (KO) mice. a** CD31 staining and RNAscope for *Ddc* in the cortex of a NG2-dsRed mouse. Yellow box shows zoom-in image from Fig. 7a. **b** Zoom-in on ECs and pericytes and quantification of colocalization with *Ddc* RNA puncta. **c-e** *Ddc*

knockout in $Ddc^{fl/fl}$ $VEC^{CRE}$ mice or $Ddc^{fl/fl}$ mice injected with AAV-BI30-Cre largely reduced endothelial DDC fluorescence on a protein level (c) as quantified from images such as shown in (d) and (e). Bars show the averages of cells (n=3, 3, 9, 7 for $\text{Ddc}^{fl/fl}$, $\text{Ddc}^{fl/fl}$ $\text{VEC}^{Cre}$, BI30-Cre and $\text{Ddc}^{fl/fl}$ BI30-Cre, respectively, from 1 male and 3 female P39-P42 mice). Yellow arrows show neuronal axon varicosities (V) stained for DDC in both ctrl and endothelial *Ddc* knockout mice. Source data are provided as a Source Data file.

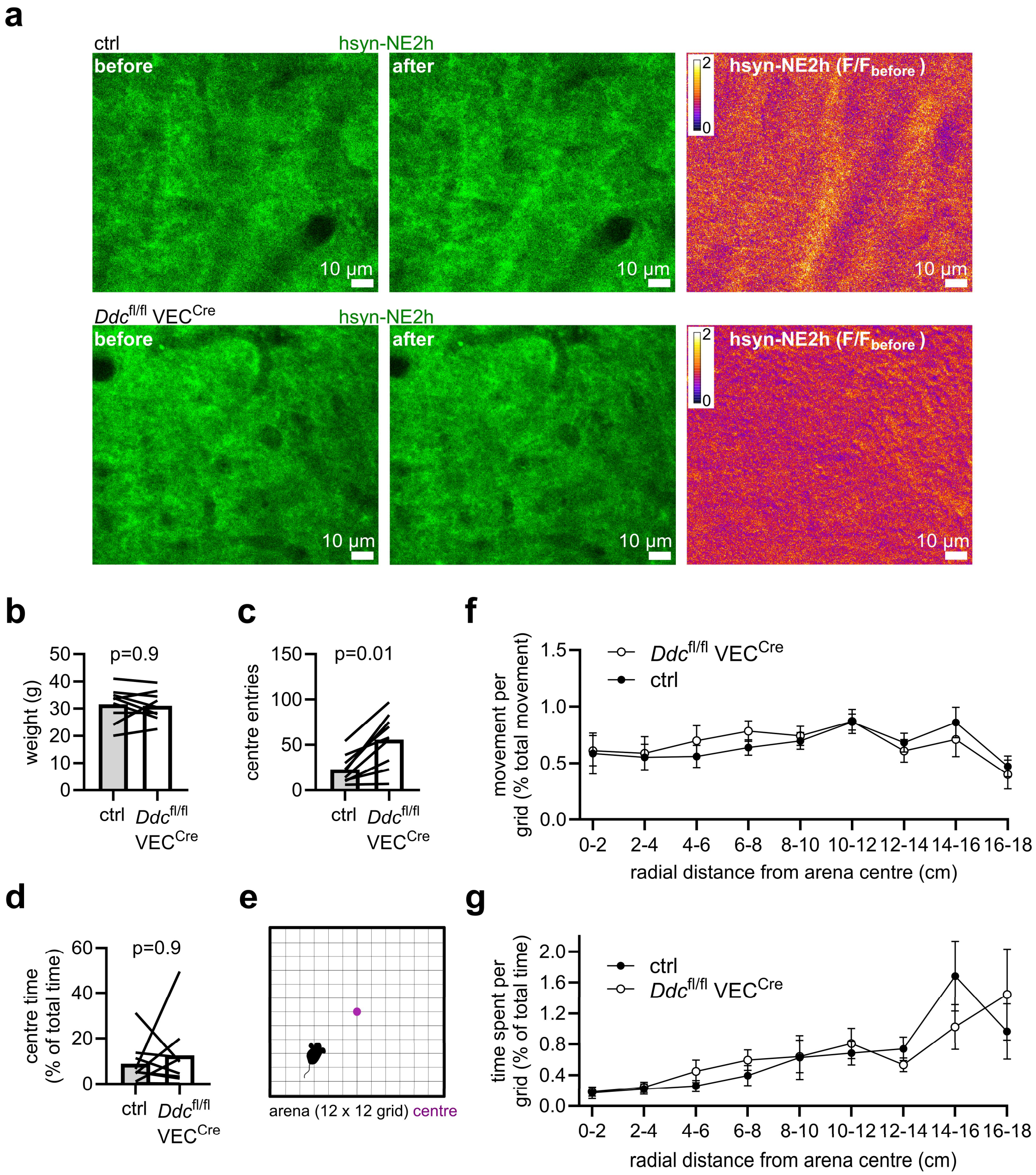


**Supplementary Figure 9: Weight, anxiety-like behaviour and droxidopa-evoked changes in NE2h in *Ddc*$^{fl/fl}$ VEC$^{Cre}$ mice.** **a** In vivo two-photon imaging of NE2h in the cortex of awake ctrl and *Ddc*$^{fl/fl}$ VEC$^{Cre}$ mice before and after droxidopa treatment. Left and middle images re-produced from Fig. 7c. Right images show the droxidopa-evoked change in hsyn-NE2h fluorescence ($F_{after}/F_{before}$). **b** Weight is unchanged in untreated *Ddc*$^{fl/fl}$ VEC$^{Cre}$ mice compared to controls. P value: unpaired t test with Welch’s correction. **c-d** $Ddc^{fl/fl}$ $VEC^{Cre}$ mice treated with carbidopa and droxidopa show increased centre entries (c) but no change in centre time (expressed as % of total time) (d), during free exploration in an open field arena (see Methods). (c) P value: unpaired t test. (d) P value: Mann Whitney test. **e-g** Analyses per grid across a 12 x 12 grid (e) reveals no change in movement (f) or time spent (g) per grid quantified in 2 cm intervals as a function of distance from arena centre. Error bars show +/- SEM. Source data are provided as a Source Data file.

### Supplementary Videos

**Supplementary Video 1:** In vivo two-photon imaging z-stack in the mouse cortex following topical application of false fluorescent neurotransmitter 270 (FFN270). Z-stack step size is indicated in the top left. Related to Fig. 3c-d.

**Supplementary Video 2:** In vivo two-photon imaging z-stack in the mouse cortex following topical application of false fluorescent neurotransmitter 270 (FFN270) color-coded by cortical depth. Z-stack step size is indicated in the top left. Related to Fig. 4c.

**Supplementary Video 3:** In vivo two-photon imaging z-stack in the mouse cortex following topical application of false fluorescent neurotransmitter 270 (FFN270) and SR101. Z-stack step size is indicated in the top left. Related to Fig. 4d.
